# Learning the RNA Off-Target Landscape of Base Editors

**DOI:** 10.64898/2026.12.22.776155

**Authors:** Shahar Harel, Elizabeth Berlin, Michelle Shmuel-Eidelman, Gal Chechik, Erez Y. Levanon

## Abstract

Base editors are powerful tools for introducing precise changes into DNA or RNA without cutting both strands of DNA. Their ability to correct disease-associated mutations makes them promising for gene therapy. Cytidine and adenosine editors use enzymes called deaminases, which can also unintentionally modify thousands of cellular RNA positions, potentially altering protein function. Although RNA sequencing has revealed widespread off-target editing and recurrent hotspots, individual editing events are often sparse and inconsistently detected. Whether underlying RNA susceptibility can be predicted and transferred between editors remains unclear. Here, we introduce **BE-RNAmap**, a deep learning model predicting RNA off-target susceptibility from sequence and predicted secondary structure. Across 14 editor datasets, the top-ranked 0.1% of coding positions exhibited editing indices 8–83 times the transcriptome-wide coding average. Despite the apparent stochasticity of individual events, susceptible positions showed reproducible, deaminase-specific preferences that transferred across studies and related constructs. Variants engineered to reduce off-target activity retained predictable residual susceptibility, sometimes better predicted by models trained on related editors than by models trained on the variants themselves. Endogenous RNA editing patterns also provided partial predictive information. The model further prioritized potentially harmful edits, including premature stop codons, supporting more focused safety assessment.

## 1 Introduction

Base editing has emerged as a promising approach for precise genetic modification, enabling targeted changes to individual DNA bases without introducing double-strand breaks [1, 2, 3]. This capability has advanced gene-function studies and entered clinical testing, including in vivo editing of *PCSK9* in patients with hypercholesterolemia [4]. Two major classes of DNA base editors are cytosine base editors (CBEs), which convert C*·*G base pairs to T*·*A, and adenine base editors (ABEs), which convert A*·*T to G*·*C. Both rely on enzymes called deaminases, which chemically modify specific nucleotides. Related technologies also use deaminases to edit RNA directly, including ADAR-based editors that convert adenosine to inosine [5].

Despite their precision at intended targets, base editors can also introduce unintended changes. An important safety concern is **off-target RNA editing**, in which the deaminase modifies cellular RNA independently of the intended target or guide RNA [6, 7]. This activity can affect thousands of positions throughout the transcriptome, potentially altering protein sequences, introducing premature stop codons, or disrupting normal RNA processing. Unlike permanent DNA mutations, RNA edits do not alter the genomic sequence and are generally transient, although their biological effects may depend on editing frequency and the duration of editor activity. Importantly, because this unintended activity arises from the deaminase itself, improving guide RNA specificity does not necessarily eliminate it.

The extent of RNA off-target editing has become increasingly clear through transcriptome-wide sequencing studies. Early studies demonstrated that both cytidine and adenosine DNA base editors can induce widespread RNA editing [6, 7]. However, most unintended edits occur at very low frequencies and are distributed across thousands of positions, making them difficult to detect individually. To overcome this limitation, previous work introduced the *editing index*, which measures the overall frequency of editing-related sequence changes across a large collection of RNA positions rather than requiring each edited site to be detected independently [8, 9, 10]. Using this approach, researchers identified substantial variation in RNA off-target activity between editors, with reported increases in coding-region editing indices ranging from approximately 0.004% to 3% [8]. More recently, transcriptome-wide analyses revealed that editing is not distributed uniformly: certain genes and exons repeatedly accumulate higher editing levels, forming reproducible off-target hotspots [11].

These observations suggest that RNA off-target editing is not entirely random. Deaminases naturally recognize particular RNA sequence and structural features, and some, including APOBEC and ADAR enzymes, are involved in endogenous RNA editing [12, 13, 14]. When incorporated into engineered editors, these enzymes may retain aspects of their natural RNA substrate preferences. Indeed, previously identified off-target hotspots exhibit sequence and structural characteristics resembling those of the corresponding deaminase’s natural targets [11].

Computational approaches have predicted guide-dependent DNA off-target editing [15], and recent work has demonstrated that sequence language models can identify CBE-induced RNA off-target sites and estimate tissue-specific risk [16]. However, beyond predicting individual editing events, it remains unclear whether RNA off-target susceptibility reflects reproducible molecular preferences that are conserved across editor constructs and independent studies, and how these preferences depend on deaminase identity. Furthermore, the relative contributions of RNA sequence and secondary structure to off-target susceptibility across different deaminases remain largely unexplored. As base editors are increasingly engineered to reduce unintended RNA editing [17, 18, 19, 20], understanding these transferable preferences could help distinguish *where* an editor preferentially acts from *how much* editing it induces.

Here, we introduce **BE-RNAmap**, a deep learning model integrating RNA sequence and predicted secondary structure to learn off-target susceptibility and investigate its transferability across editors (Figure 1). We analyze published RNA-sequencing data from 14 editor datasets spanning engineered TadA, APOBEC, and ADAR deaminases, evaluating predictions on genes excluded from model training. We show that the highest-ranked 0.1% of RNA positions exhibit editing levels approximately 8 to 83 times higher than the transcriptome-wide average, allowing a small set of predicted positions to capture strongly elevated off-target activity. Importantly, we demonstrate that these preferences depend strongly on deaminase identity: predictions transfer between different constructs carrying the same enzyme, including across independent studies, but transfer poorly between unrelated deaminases, even when they edit the same nucleotide. We further find that engineered variants designed to reduce RNA off-target activity retain predictable patterns of susceptibility, and that naturally occurring RNA editing can provide useful predictive information about engineered editors.

**Figure 1:**
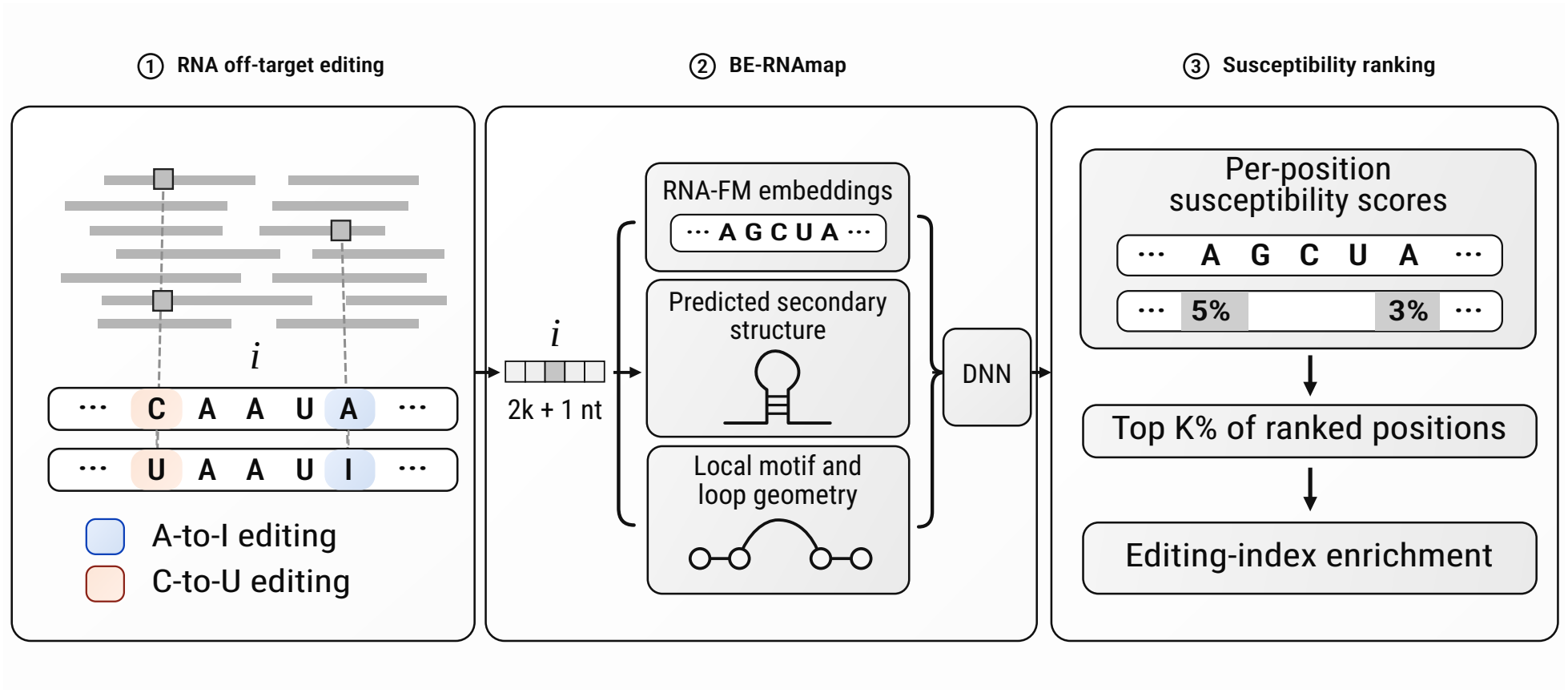
Overview of RNA off-target editing and the BE-RNAmap prediction framework. *(1)* Base editors can induce unintended RNA modifications, illustrated by A-to-I and C-to-U editing events detected through RNA sequencing. *(2)* BE-RNAmap integrates pretrained RNA language-model representations, predicted secondary structure, and local sequence and structural features through a self-attention network to estimate position-level RNA off-target susceptibility. *(3)* Positions are ranked by predicted susceptibility, and the highest-ranked fraction defines a high-susceptibility RNA panel. Predictive performance is assessed by comparing the observed editing index within this panel with that across all scored positions. **Alt text:** Three panels show RNA sequencing reads with A-to-I and C-to-U editing, the BE-RNAmap model and the resulting ranking of RNA positions. The model combines RNA-FM embeddings, predicted secondary structure and local motif and loop features. The highest-ranked positions form the panel used to measure editing-index enrichment.

Finally, we investigate the potential biological consequences of these predicted off-target sites, including cytidine edits that introduce premature stop codons and edits corresponding to known pathogenic or cancer-associated variants. Our results demonstrate that RNA off-target susceptibility is predictable and strongly associated with deaminase identity. By separating the positions most vulnerable to editing from the overall level of editor activity, BE-RNAmap provides a framework for prioritizing potentially harmful RNA edits and informing the safety assessment of existing and newly engineered base editors.

## 2 Materials and Methods

We analyzed published RNA-sequencing data to quantify guide-independent RNA editing and predict susceptible coding positions from local sequence and inferred RNA structure. The workflow comprised RNA-seq processing, per-position editing measurements, gene-held-out model training, construction of high-susceptibility panels, transfer between editor constructs and endogenous deaminases, and functional annotation. Additional details on sample metadata, quality control, model implementation and statistical analyses are provided in the Supplementary Methods and Tables.

### 2.1 RNA-seq datasets and study design

We analyzed 14 editor datasets from published studies, representing 12 distinct editor constructs since ABEmax and ABE8e each appear in two independent studies (Supplementary Table S12). These comprise eight datasets for TadA-based ABEs, three for APOBEC-based CBEs, and three for ADAR-based RNA editors. The ADAR2 catalytic domain was represented in ADAR2DD-E488Q and REPAIRv1, whereas MCP-ADAR1dd contained ADAR1; rat APOBEC1 and human APOBEC3A were treated as distinct cytidine deaminases. We included two previously engineered low-RNA-off-target variants, miniABEmax-V82G [17] and ABEmax-E59A/V106W [18, 19]. Within each study, treated replicate or distinct-guide RNA-seq libraries were pooled for each construct; corresponding untreated libraries were pooled separately, with study-level controls shared where appropriate. Study accessions, individual library counts, deaminase assignments and shared-control relationships are supplied in Supplementary Table S12.

### 2.2 Read processing and editing measurements

RNA-seq reads were aligned to hg38 using STAR [21], in paired-end or single-end mode as appropriate. Only uniquely mapped primary reads were retained; positional duplicates, secondary or supplementary alignments, and failed-quality reads were removed with SAMtools-based processing [22]. Bases required mapping quality *≥* 25 and base quality *≥* 30. We counted the editor-consistent mismatch and total coverage at each sense-strand coding target base: A-to-G for TadA and ADAR editors (reflecting A-to-I editing), and C-to-T for APOBEC editors (reflecting C-to-U editing), following the coverage-weighted editing-index method [9, 10, 11] rather than significance-based per-site variant calling. No significance threshold for individual variant calls was applied, allowing low-frequency changes to contribute to aggregate editing. Positions with treated coverage *≥* 10 reads were eligible for scoring. A negative binary label indicates that the observed editing signal fell below the specified threshold and does not exclude low-frequency editing.

#### Strand assignment and extraction validation

For each RNA-seq study, we evaluated both library strand conventions and selected the one yielding the strongest expected editing signal in the annotated transcript orientation. This assignment was cross-checked against library protocol information and read-orientation analysis where available. To validate editing measurements, we compared the expected nucleotide-conversion channel (A-to-G for TadA/ADAR; C-to-T for APOBEC) with the alternative mismatch channel and examined matched study-specific untreated controls. The alternative channel served as a background and alignment-error control rather than a direct estimate of the false-discovery rate (Supplementary Methods SM2; Table S2).

### 2.3 Coding-position universe and filtering

Coding coordinates were taken from UCSC refGene [23], using one representative transcript per gene, selected by widest genomic coding-sequence span, on chromosomes 1–22, X and Y. Positions with treated editing rates *≥* 90% were excluded from the evaluation universe to reduce the influence of potential germline mismatches. We did not otherwise exclude catalogued variants or repetitive elements. Where binary labels were required, positions with an editing rate *≥* 1% were classified as positive. Host-gene expression was approximated by total RNA-seq coverage rather than separate transcript-quantification estimates.

### 2.4 Editing index and editor-associated ADAR activity

For a set of positions *S*, the coverage-weighted editing index [9, 10] was defined as

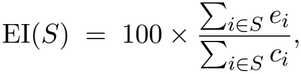

where *e_i_* is the number of editor-consistent mismatched reads and *c_i_* the total read coverage at position *i*. The same definition was used for coding-position panels and genes. For TadA and APOBEC editors, the editing index was calculated directly on treated counts; untreated counts were evaluated at the same positions as a separate background comparison. Here, “transcriptome-wide” denotes the construct’s covered coding target-base universe rather than all expressed RNA. ADAR-derived RNA editors share substrate chemistry with endogenous ADAR activity. To estimate the editor-associated component, we calculated a per-position difference between treated and matched control editing rates, *δ_i_* = max(*r_i,_*_treated_ *− r_i,_*_control_, 0). For ADAR analyses, aggregate editor-associated activity was the coverage-weighted mean of these differences, using treated coverage as weights. This clipped difference measures increases above background but does not completely separate native and introduced editing, particularly for weak ADAR signals.

### 2.5 Sequence, structural features and BE-RNAmap

BE-RNAmap predicts the susceptibility of individual RNA positions to off-target editing using three complementary representations of their local sequence and predicted secondary structure (Supplementary Figure S2). Each position is represented by a 201-nucleotide genomic sequence window centered on the target base and oriented along the annotated transcript.

#### RNA representations

First, the pretrained RNA language model RNA-FM [24] encodes the sequence into 640-dimensional nucleotide embeddings. Mean, maximum and standard-deviation pooling over the central 51 nucleotides, together with the embedding of the target nucleotide, produce four 640-dimensional vectors. Second, the local sequence motif is represented by one-hot encoding the target nucleotide and its *±*10 neighboring positions (84 features). Third, ViennaRNA [25] predicts secondary structure using minimum-free-energy folding. Structural information is represented by a 51 *×* 51 base-pair contact map, together with nine descriptors of local pairing and loop geometry, including whether the target nucleotide is unpaired, loop size and nearby stem lengths.

#### Model architecture

BE-RNAmap integrates these inputs using a transformer that learns interactions between the representations. The four RNA-FM vectors, a convolutionally encoded structural map and the combined motif and loop features are each projected into 128-dimensional tokens. The structural map is processed by two convolutional layers (16 and 32 filters) and compressed into a 64-dimensional representation before projection. The six resulting tokens, together with a learned classification token, are processed by two transformer layers [26], each applying four-head self-attention followed by a position-wise 128–256–128 feed-forward block, with residual connections and 0.1 dropout. A linear prediction head produces a susceptibility score for each position. Attention operates across the six feature representations of a position, rather than across individual nucleotides. All inputs are derived from reference sequence and predicted structure, without using observed editing measurements.

### 2.6 Prediction targets, training and held-out evaluation

For TadA and APOBEC-based editors, the target was the treated editing rate *r*, transformed as log(1 + 100*r*) to reduce the influence of highly edited positions while preserving sensitivity to low editing rates, and optimized using mean-squared-error loss. For ADAR-based editors, endogenous A-to-I editing complicates attribution of the observed signal to the introduced editor. We therefore modeled the clipped treated-minus-control difference, which concentrates observations at zero, as binary classification of positions with *δ_i_ ≥* 0.01, using focal loss (*γ* = 2, *α* = 0.25) to reduce the influence of easily classified positions. Thus, ADAR models predict an edited-site classification propensity rather than a calibrated probability, whereas TadA and APOBEC models predict transformed editing rates. All models were optimized with AdamW (learning rate 2 *×* 10^−3^, weight decay 10^−4^) for 20 fixed epochs.

Evaluation used five-fold cross-validation grouped by gene, with all positions from a gene assigned to the same fold and edited-site prevalence approximately stratified across folds. Each position was predicted only by a model trained on the other four folds, ensuring that its gene was excluded from training. Held-out predictions were concatenated to produce a single out-of-fold ranking across the full scored universe, from which all performance metrics and high-susceptibility panels were calculated. Training folds were capped at 400,000 positions. Unedited positions were subsampled to maintain at least one negative per positive, and when the resulting set exceeded the cap, both classes were randomly subsampled. The modality ablation followed the same sampling and evaluation protocol across models. Comparisons used matched test coordinates and fold assignments. Performance was assessed using per-site AUROC and editing-index enrichment within the highest-ranked positions.

### 2.7 Baselines and input ablation

We compared BE-RNAmap with four baseline models to assess the contributions of sequence and structural information: (1) *k*-mer, a sequence-based lookup assigning each position the mean editing rate of its central pentanucleotide, estimated from training data; (2) PWM (position-weight matrix), which scores nucleotide preferences across the *±*10-nucleotide sequence window; (3) structure-only, a neural network trained exclusively on predicted RNA structural features; and (4) RNA-FM-only, a neural network using the pretrained RNA-FM embedding of the target nucleotide without additional sequence or structural features. All models were evaluated on identical held-out positions using the same gene-based cross-validation folds. Performance was compared using per-site AUROC and editing-index enrichment within the top-ranked 0.1% of positions (Figure 8; Supplementary Table S5).

### 2.8 Susceptibility panels and hotspot rankings

For each construct, we ranked all eligible positions by out-of-fold model score and defined panels from the upper 0.1%, 0.5%, 1% and 5%, with 0.1% as the primary threshold. Panel enrichment was calculated as the editing index of the top-ranked positions divided by the editing index across all scored positions for the same construct. It measures how much more editing activity is concentrated in the predicted panel relative to the transcriptome-wide average. Unlike binary precision@K, this metric accounts for the magnitude of editing at each position, weighted by sequencing coverage. A value of one indicates no enrichment, and higher values indicate greater editing activity within the selected panel, not the fraction of all edited reads captured. Identical positions were evaluated in untreated controls where available. For ADAR, the editor-associated difference was used in place of the raw editing index. To obtain gene rankings, position-level predictions were aggregated over the gene’s coding positions, weighted by sequencing coverage. Figure 6 displays the union of the top-ranked 1% of genes for each construct, restricted to genes with *≥* 20 covered target positions in all constructs.

### 2.9 Cross-study and cross-construct transfer

To assess whether learned RNA off-target preferences generalize between editors, we applied models trained on a source editor to independently measured target-editor positions, without retraining or calibration on target data. To preserve gene-held-out evaluation, each target position was scored using a source model trained without the corresponding gene, even when the source and target datasets covered overlapping genomic positions. Comparisons were grouped into three categories: (1) replication, the same construct measured in independent studies; (2) same deaminase, different constructs sharing a deaminase lineage; and (3) cross-deaminase, editors carrying different deaminases that target the same nucleotide. Comparisons between ADAR1- and ADAR2-based editors were considered separately because these enzymes are distinct but closely related, with homologous catalytic domains, and therefore do not fit the same-deaminase or unrelated-deaminase categories. Comparisons within the same study were identified separately. Within the same-deaminase category, transfer from a parent construct to an engineered variant derived from it is designated as parent-construct transfer in Supplementary Table S10.

Transfer performance was evaluated using three complementary metrics: editing-index enrichment within the target’s top 0.1% predicted positions, agreement between predicted and observed hotspot genes using coverage-stratified odds ratios, and Spearman correlation between predicted and measured editing rates at edited positions (Figure 3). Coverage-only rankings and target-trained out-of-fold models served as references. Panel agreement was evaluated on co-covered coordinates, and recurrent observed sites were assessed relative to coverage-preserving permutations. We additionally compared BE-RNAmap with the published RNAOffScan models [16] under the same evaluation framework, using the released RNAOffScan parameters without retraining (Supplementary Methods SM7; Supplementary Table S15).

### 2.10 Endogenous-to-engineered editing transfer

To investigate whether natural deaminase preferences predict engineered RNA off-target activity, we trained separate models on RNA-editing reference datasets for APOBEC1 (968 labeled positions) [12, 27], APOBEC3A (6,826), and ADAR (59,458; REDIportal [28]). For APOBEC3A, 3,523 positions overlapping the BE4max-A3A evaluation universe were excluded to prevent training overlap. Each source model was then applied to the corresponding engineered editor without target-specific training or calibration. Performance was compared with coverage-only rankings, target-trained models, and a mismatched APOBEC1-to-APOBEC3A control. TadA editors were excluded because there is no corresponding endogenous human RNA-editing enzyme.

### 2.11 Functional and clinical annotation

To assess the potential biological consequences of predicted RNA off-target editing, we annotated the nucleotide changes each editor could introduce. We first identified coding cytidines whose C-to-U conversion would generate premature stop codons and evaluated BE3 predictions across 458,288 covered candidate positions using gene-held-out AUROC, precision-recall and panel enrichment. Predictions were also compared with coverage-only rankings and evaluated within host-gene coverage strata. For broader functional assessment, each candidate edit was converted to its strand-correct genomic substitution and matched to pathogenic or likely pathogenic ClinVar variants [29], gnomAD population variants [30, 31], and recurrent (*≥* 2 samples) COSMIC somatic mutations [32]. OncoKB and the COSMIC Cancer Gene Census identified cancer-driver genes [33, 34], while AlphaMissense and phyloP provided predicted missense pathogenicity and evolutionary conservation scores [35, 36]. Clinical variant matching required the exact nucleotide substitution rather than gene-level overlap. Annotation versions and scoring procedures are detailed in Supplementary Methods.

### 2.12 Statistical analysis and controls

Experimental background was assessed using matched study-specific control RNA-seq libraries, comprising untreated or control-transfected samples as appropriate. Editing at the same positions was compared between treated and control samples, with ADAR analyses using the treated-minus-control difference to account for endogenous RNA editing.

Editing-index enrichment was evaluated relative to each construct’s complete scored universe (Section 2.8). For functional and clinical analyses, predicted panels were compared with equally sized reference sets matched by local trinucleotide sequence and sequencing coverage decile. Cancer-driver analyses used expression and length-matched non-driver genes. Coverage-only rankings provided an additional control for sequencing-depth effects.

To account for dependence between positions within the same gene, uncertainty was estimated using gene-level bootstrap resampling. Confidence intervals and paired model comparisons used 1,000 to 2,000 replicates, while the 14-dataset model comparison used 2,000 replicates with Holm correction against each dataset’s strongest baseline. Functional, clinical and cancer-associated enrichment analyses were evaluated using nominal 95% gene-level bootstrap confidence intervals. Further details are provided in Supplementary Methods.

## 3 Results

### 3.1 Predicting RNA positions with elevated off-target editing activity

To test whether local RNA context predicts off-target susceptibility, BE-RNAmap ranked covered coding positions by their predicted editing scores. We compared the observed editing index in the highest-ranked positions with each construct’s complete scored universe. All results were evaluated on genes excluded from model training.

Across all 14 editor datasets, the model identified small sets of positions with substantially elevated editing activity (Figure 2). The highest-ranked 0.1% of positions exhibited editing indices 8–83 times the transcriptome-wide average. Enrichment decreased progressively as larger fractions of the transcriptome were included, indicating that the highest-ranked positions concentrated the greatest off-target editing activity. This pattern was observed across all three deaminase classes: engineered TadA-based adenosine editors, APOBEC-based cytidine editors, and ADAR-based RNA editors. Per-construct editing indices and enrichments at every panel size are given in Supplementary Table S1.

**Figure 2:**
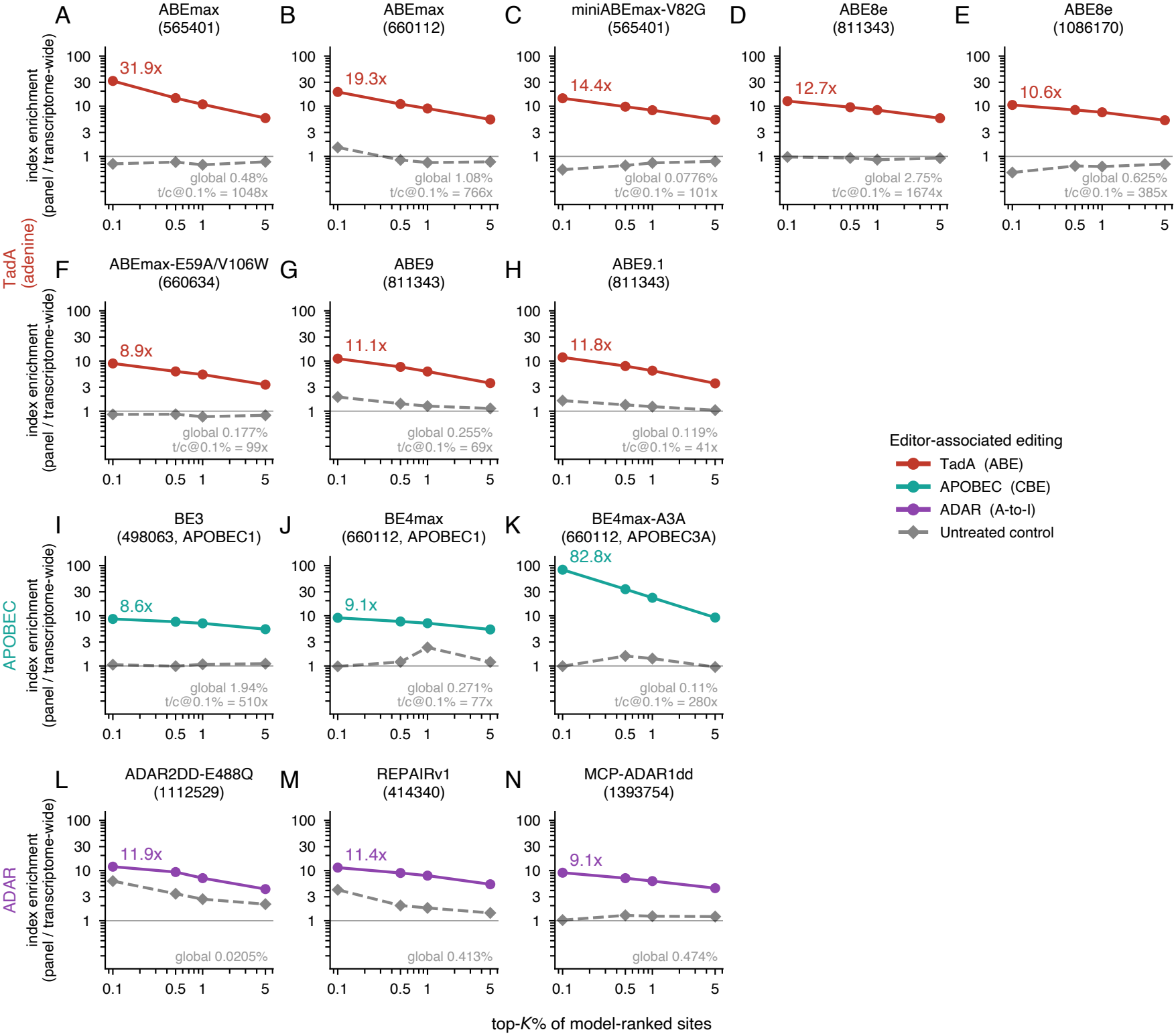
Predicted high-susceptibility RNA positions concentrate off-target editing across 14 editor datasets. The 14 datasets represent 12 distinct constructs, with ABEmax and ABE8e each characterized in two independent studies. For each dataset, coding RNA positions were ranked by BE-RNAmap using held-out-gene predictions. The curves show the observed editing-index enrichment within the top-ranked fraction of positions (0.1–5%), calculated as the editing index of the selected positions divided by the transcriptome-wide index. Constructs are grouped by deaminase class: TadA-based ABEs (A–H), APOBEC-based CBEs (I–K), and ADAR-based RNA editors (L–N). Each panel reports the enrichment at the top 0.1%, the transcriptome-wide editing index, and, where applicable, the treated-to-control ratio. For TadA and APOBEC editors, solid and dashed lines show editing-index enrichment in treated and matched untreated samples, respectively. For ADAR editors, solid lines show enrichment of editing increases above matched-control levels (positive treated-minus-control difference), already accounting for endogenous editing. Dashed lines show enrichment of endogenous editing in untreated samples at the same predicted positions, illustrating why this correction is necessary. **Alt text:** Fourteen line plots show editing-index enrichment as the top-ranked fraction of positions increases from 0.1% to 5%. At 0.1%, enrichment ranges from 8.6-fold for BE3 to 82.8-fold for BE4max-A3A. Solid curves for editor-associated editing decline as panels expand and lie above dashed curves for untreated controls.

The degree of enrichment varied considerably between editors, reflecting differences in how their editing activity is distributed across RNA positions (Figure 2). For example, ABEmax exhibited particularly strong enrichment among its highest-ranked positions, whereas other TadA-based editors showed more moderate but consistent enrichment. The strongest concentration was observed for the APOBEC3A-based cytidine editor, whose predicted panel was approximately 83-fold enriched relative to its transcriptome-wide editing index. This highly concentrated activity is consistent with the pronounced substrate preferences previously reported for APOBEC3A [13, 37, 38, 39]. These findings suggest that different deaminases vary not only in their overall RNA editing activity but also in the selectivity of their RNA substrates.

To distinguish editor-induced RNA editing from background variation, sequencing artifacts, and naturally occurring editing, we evaluated the same predicted positions in matched untreated samples (Figure 2). For the TadA and APOBEC-based DNA editors, the untreated editing index generally remained near its transcriptome-wide background level, while the corresponding treated samples showed substantial enrichment. This contrast indicates that the elevated editing signal is associated with editor expression rather than simply reflecting positions with high background mismatch rates.

ADAR-based editors require additional consideration because ADAR enzymes naturally modify cellular RNA [40]. Consequently, some positions affected by engineered ADAR editors are also edited in untreated cells. To estimate editor-associated activity above the endogenous background, we evaluated the increase in editing relative to matched untreated controls. The resulting predictions remained enriched across all three ADAR constructs, indicating that the model captures susceptibility beyond the endogenous editing background. Interestingly, endogenous editing itself was more concentrated at the predicted positions for the two ADAR2-based constructs than for the ADAR1-based construct. This observation is consistent with previously reported differences in the substrate preferences of ADAR1 and ADAR2 [41, 42] and suggests a possible connection between endogenous RNA editing and the off-target activity of engineered editors.

Editors with markedly different transcriptome-wide editing levels could exhibit similar enrichment within their highest-ranked positions. For example, ABE8e, ABE9, and ABE9.1 showed comparable enrichment profiles despite substantial differences in overall editing activity (Figure 2). Thus, an editor with relatively low overall RNA editing activity can still preferentially affect a recognizable subset of susceptible positions. This distinction suggests that the molecular preference for particular RNA substrates can be considered separately from the total amount of editing induced.

The two engineered low-off-target variants, miniABEmax-V82G and ABEmax-E59A/V106W, provide an informative example. Both were designed to reduce unintended RNA editing and exhibited substantially lower editing indices than their parent editors (Figure 2). Nevertheless, BE-RNAmap continued to identify positions with elevated residual activity in both variants. These results demonstrate that reduced off-target activity does not necessarily eliminate the underlying preference for susceptible RNA contexts.

To test whether predictions reflected gene expression or conservation, we evaluated enrichment within groups of genes with similar coverage-derived expression levels. Predicted panels remained enriched across these groups (Supplementary Table S7), while susceptibility showed little association with evolutionary conservation after accounting for coverage, apart from a modest negative association for ADAR2DD-E488Q. These findings indicate that predictions capture local RNA preferences beyond sequencing depth or conservation.

### 3.2 RNA off-target preferences are deaminase-specific and transferable across editors

The results above demonstrate that RNA off-target susceptibility can be predicted within individual editor constructs. We next asked whether these preferences are unique to each construct or reflect an intrinsic property of the deaminase it carries. Base editors combine a targeting system with a deaminase enzyme, whose activity on RNA can occur independently of the intended target. If the deaminase determines which RNA sequences are susceptible, different editors carrying the same enzyme should preferentially modify similar positions, even when their overall editing activity or experimental conditions differ. Conversely, editors using different deaminases may target distinct positions, even when they modify the same nucleotide.

To investigate this, we compared RNA editing patterns and model predictions across constructs within and across studies. We considered three levels of similarity: the same editor measured in different laboratories, different constructs sharing a deaminase, and constructs carrying different deaminases that target the same nucleotide. For each comparison, we used a model trained on the source editor to rank RNA positions in the target editor, then evaluated these predictions using the target’s independently measured editing activity. We examined agreement at both the gene and individual nucleotide levels, allowing us to distinguish broad similarities in affected genes from the specific RNA positions preferred by each enzyme (Figure 3).

**Figure 3:**
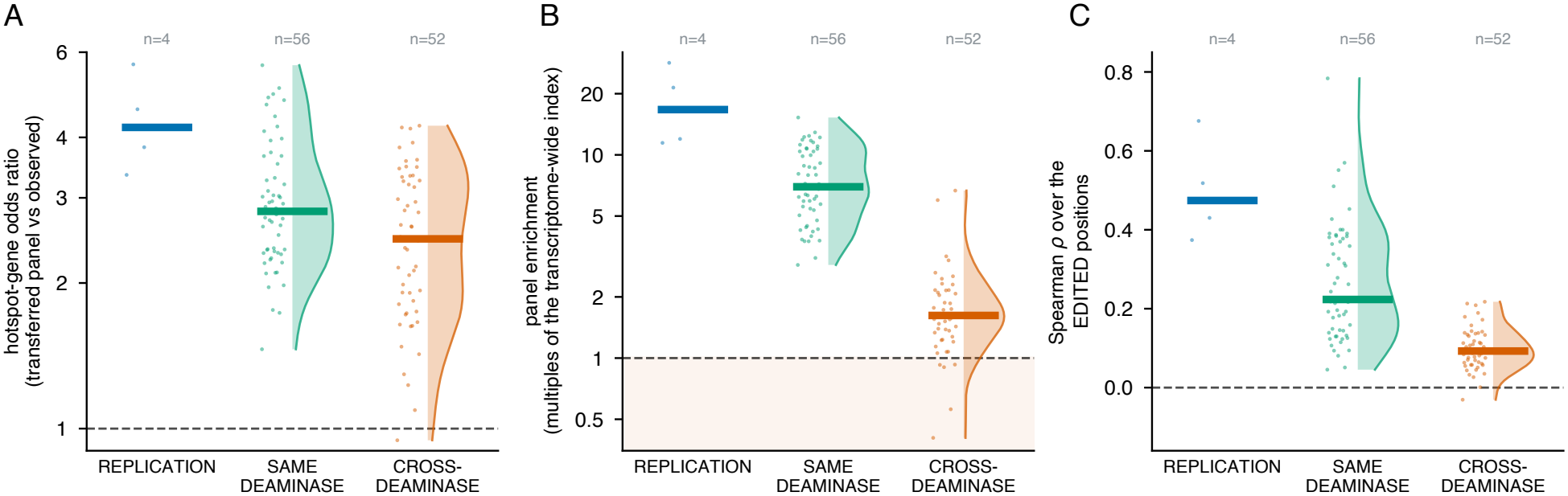
RNA off-target preferences are more strongly conserved between editors sharing a deaminase lineage. Source-trained models were applied to target-editor datasets without target-specific training. Ordered comparisons were grouped into replication across studies (*n* = 4), different constructs sharing a deaminase (*n* = 56), and different deaminases targeting the same nucleotide (*n* = 52). Cross-construct comparisons included both within-study and between-study pairs. *(A)* Agreement between predicted and observed hotspot genes, expressed as a coverage-stratified odds ratio. *(B)* Editing-index enrichment within the target’s top 0.1% of transferred predictions, relative to its transcriptome-wide index. The shaded region below 1 indicates panels with lower editing activity than the transcriptome-wide average. *(C)* Spearman correlation between transferred predictions and observed editing rates at edited positions. Points represent ordered source-target comparisons; horizontal bars indicate group medians. **Alt text:** Three plots show hotspot-gene agreement, editing-index enrichment and site-level Spearman correlation. In each plot, horizontal median bars are highest for the same construct across studies, intermediate for different constructs sharing a deaminase and lowest for different deaminases targeting the same nucleotide. Several cross-deaminase comparisons fall below an enrichment of one in panel B.

#### Editing preferences are reproducible across independent studies

We first compared identical editor constructs measured in different laboratories. Although experimental conditions differed, including editor exposure and RNA sequencing protocols, the predicted high-susceptibility positions remained strongly enriched for editing in the independent datasets (Figure 3). Transferred predictions performed comparably to models trained directly on the target measurements, indicating that the learned preferences are not restricted to a particular experiment. The experimentally observed editing sites also showed substantial overlap between studies, well beyond that expected from sequencing coverage alone (Supplementary Table S11). Nevertheless, the exact positions identified differed between experiments, consistent with widespread low-frequency editing in which individual events are not always detected reproducibly. These findings suggest that susceptibility is more stable than the particular set of edits observed in any single experiment.

#### Editing preferences transfer between different constructs sharing a deaminase

We next examined whether the same principle extends beyond identical editors. Models trained on one construct successfully identified susceptible positions in other constructs built around the same deaminase, including across independent studies (Figure 3). Transferred panels exhibited substantially elevated editing activity, retaining a median of 55% of the enrichment achieved by models trained directly on the target construct. Agreement was evident at both gene and nucleotide resolution, suggesting that shared deaminase identity preserves more than a general preference for particular transcripts (Supplementary Table S11).

This transferability was particularly informative for two engineered variants, miniABEmax-V82G and ABEmax-E59A/V106W, designed to reduce unintended RNA editing. Although both variants substantially lowered their overall off-target activity (Section 3.1), models trained on related constructs continued to identify their remaining susceptible positions. Notably, for ABEmax-E59A/V106W, models trained on two independently characterized ABEmax datasets achieved 119% and 121% of the editing-index enrichment obtained by the model trained directly on the variant (Supplementary Table S10). This may reflect the limited editing signal available for training on a low-activity variant. These findings suggest that reducing overall off-target activity can preserve underlying RNA substrate preferences. In some cases, models trained on better-characterized parent editors may identify panels with higher residual editing activity than models trained directly on the engineered variant. Such transfer could help anticipate residual off-target liabilities before a new variant is experimentally characterized.

#### Transferability declines when the deaminase changes

To determine whether these similarities reflect the enzyme itself rather than the nucleotide being modified, we compared editors carrying different deaminases that act on the same base. In contrast to same-deaminase comparisons, predictive transfer was substantially weaker (Figure 3). The clearest example involved two cytidine deaminases, rat APOBEC1 and human APOBEC3A. Although both convert cytidines to uridines, models trained on one failed to identify the preferred RNA positions of the other, in some comparisons performing worse than an unranked selection of positions. This indicates that knowing which nucleotide an editor modifies is insufficient to predict its RNA off-target preferences.

Transfer between the related ADAR1 and ADAR2 enzymes remained relatively strong at individual RNA positions, consistent with shared substrate preferences, although gene-level agreement was comparable to other cross-deaminase comparisons. Editing preferences were most reproducible for the same construct, remained transferable between constructs sharing a deaminase, and generally weakened as the enzymes became more distinct. This pattern supports deaminase identity as a major determinant of RNA off-target susceptibility.

We further compared BE-RNAmap with both published RNAOffScan models [16], using their released parameters without retraining. In the independent-study BE4max comparison, neither approach had been trained on the target construct or its study. BE-RNAmap outperformed both RNAOffScan models, achieving 8.84-fold panel enrichment compared with 5.28-fold for the better-performing RNAOffScan model (SNL). BE-RNAmap also achieved higher per-site AUROC (0.818 versus 0.765). However, neither approach produced enriched panels for the editor carrying the distinct deaminase APOBEC3A, with all transferred predictions performing below the coverage-only baseline. These results further support the dependence of predictive transferability on deaminase identity (Supplementary Table S15).

The difference between shared genes and shared editing positions is illustrated by the TMEM11 transcript (Figure 4). This gene is affected by several editors from different deaminase classes, yet the positions modified within it depend strongly on the enzyme. Among 90 adenosines edited in at least one of the three independent TadA datasets, 31 were edited in all three, substantially exceeding the 13.9 expected by chance. These recurrent positions were strongly enriched for the preferred TadA sequence context. In contrast, the ADAR-based editors modified only 5 of these 31 positions, approximately the number expected by chance, despite targeting the same nucleotide type within the same transcript. The APOBEC1-based editor targeted cytidines at other positions. This example demonstrates why identifying an off-target hotspot gene is not sufficient to characterize an editor’s specificity: different deaminases can affect the same gene while producing distinct patterns of RNA modification.

**Figure 4:**
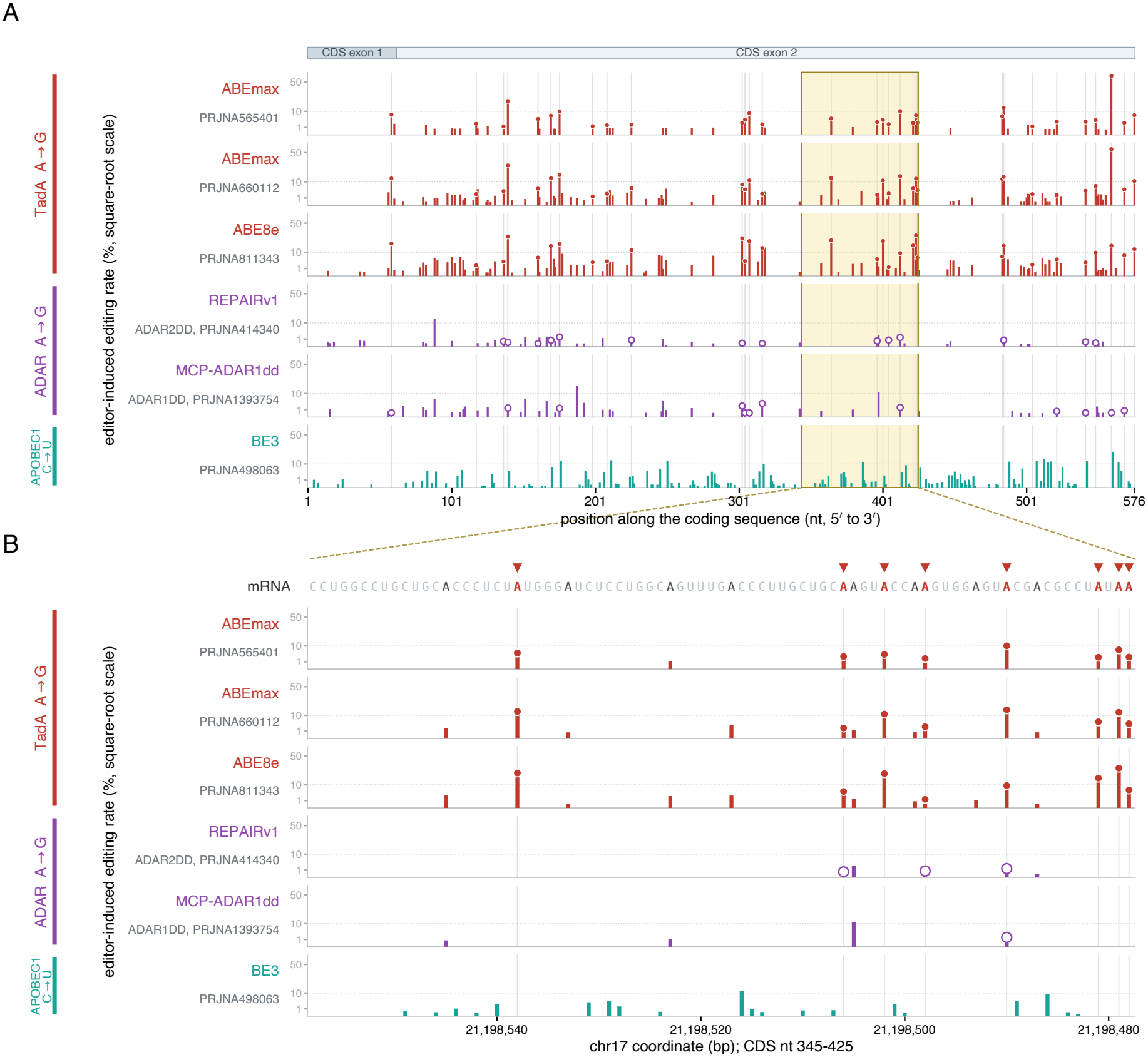
Deaminase-specific RNA editing patterns at the TMEM11 hotspot gene. Editing profiles are shown for three TadA-based datasets (ABEmax measured in two studies and ABE8e), two ADAR-based editors, and the APOBEC1-based BE3 editor. Vertical marks indicate covered positions, with height representing editor-associated editing rate. *(A)* Editing across the complete TMEM11 coding sequence (576 nucleotides, two exons). Filled circles identify positions edited by all three TadA datasets; open circles indicate the corresponding positions in the other editors. *(B)* Enlarged view of the highlighted region, showing individual nucleotide positions and their RNA sequence. Among 90 adenosines edited by at least one TadA dataset, 31 were edited in all three, compared with 13.9 expected under independence. These recurrent positions were enriched for the preferred 5*^′^*-U TadA context (17*/*31 versus 2*/*88 other covered adenosines; Fisher’s exact test, *P* = 2 *×* 10^−10^). The ADAR editors modified five of the 31 recurrent TadA positions, close to the 6.3 expected by chance. **Alt text:** Six tracks show editing rates across the two coding exons of TMEM11. In the enlarged region, filled circles mark peaks shared by all three TadA datasets. Few ADAR peaks coincide with these positions. BE3 edits cytidines elsewhere in the same region.

#### Native deaminase RNA editing provides an independent source of predictive information

Given the observed dependence of RNA off-target susceptibility on deaminase identity, we asked whether endogenous RNA editing patterns could predict the substrate preferences of engineered editors. We trained models on independent RNA editing datasets associated with APOBEC1, APOBEC3A and ADAR and applied them directly to the corresponding engineered editors without editor-specific training or calibration (Figure 5; Supplementary Table S3).

**Figure 5:**
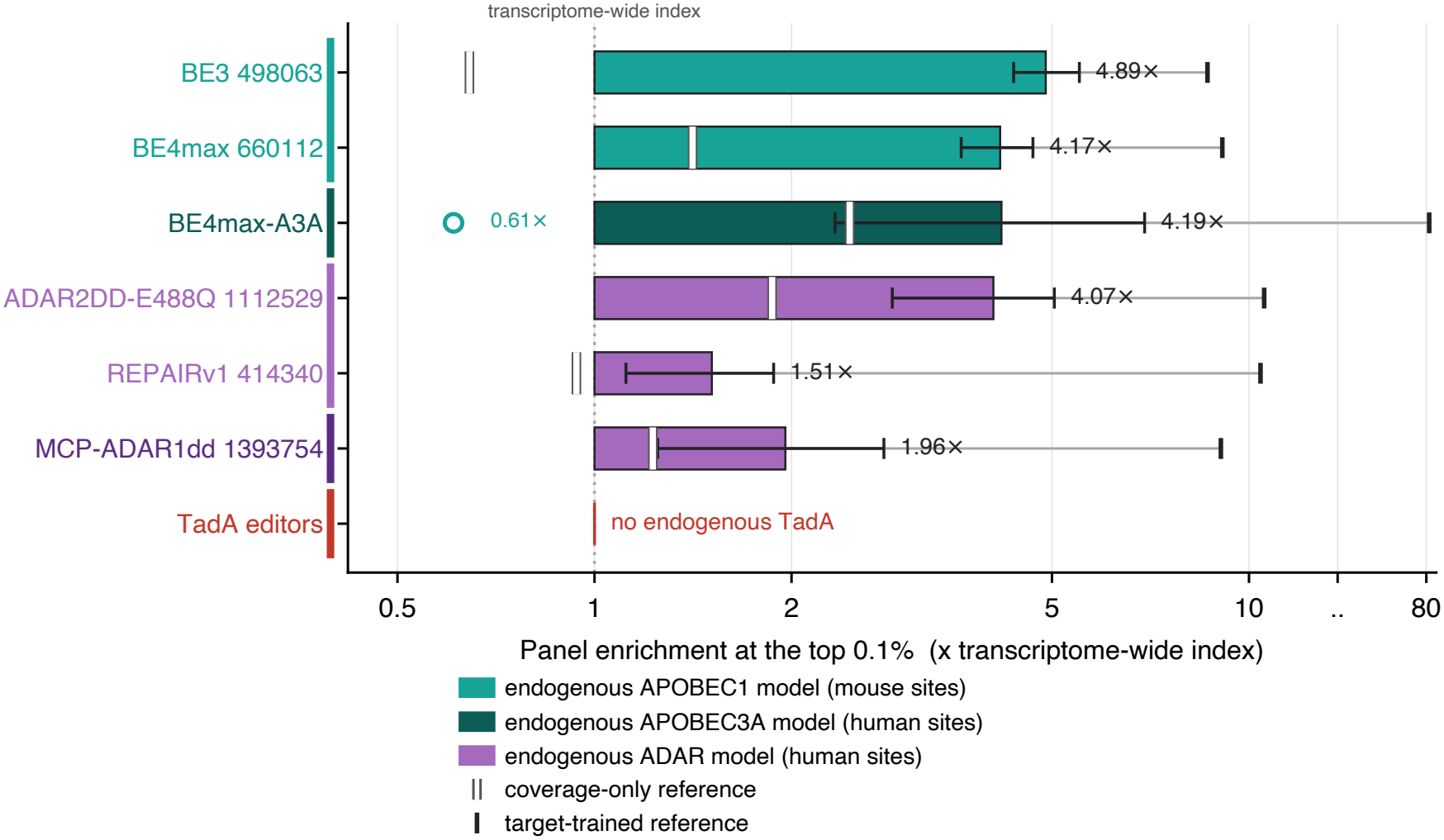
Endogenous RNA editing patterns partially predict the off-target preferences of engineered editors. Models trained exclusively on endogenous RNA editing data from APOBEC1, APOBEC3A, or ADAR were applied to engineered editors carrying the corresponding deaminases, without editor-specific training or calibration. Bars show the editing-index enrichment within the top 0.1% of predicted positions relative to each construct’s transcriptome-wide index, as the mean over five disjoint folds of the endogenous training set, with the range over those folds drawn through the bar end. White ticks indicate the performance of a coverage-only ranking, while black ticks indicate the enrichment achieved by a model trained directly on the target editor. The open circle represents a mismatched comparison in which an APOBEC1-trained model was applied to the APOBEC3A-based editor. TadA-based editors were excluded because there is no corresponding endogenous human RNA-editing enzyme. **Alt text:** Horizontal bars show editing-index enrichment in the top 0.1% of positions ranked by models trained on endogenous editing data. For BE4max-A3A, the APOBEC3A model gives 4.19-fold enrichment, compared with 0.61-fold for the APOBEC1 model, shown as an open circle. Enrichment across the three ADAR editors ranges from 1.51-fold to 4.07-fold.

These endogenous models identified RNA positions with elevated off-target activity in editors carrying the corresponding deaminases, although their performance remained below that of models trained directly on engineered-editor data. For all matched deaminase-editor pairs, mean editing-index enrichment across the five folds exceeded that obtained by ranking positions by sequencing coverage alone (Figure 5; Supplementary Table S3). Transfer was particularly evident for APOBEC1-based editors, where endogenous editing patterns provided substantial predictive enrichment. For BE4max-A3A, the model trained on human APOBEC3A editing data achieved 4.19-fold enrichment, compared with 0.61-fold for the model trained on mouse APOBEC1 data and 2.45-fold for coverage alone (Supplementary Table S3). This difference highlights the importance of enzyme identity even within the APOBEC family.

Endogenous ADAR editing patterns also provided transferable predictive information, although the signal was generally weaker than for APOBEC-based editors. The strongest enrichment was observed for ADAR2DD-E488Q, where the predicted high-susceptibility panel achieved 4.07-fold enrichment, substantially exceeding the 1.87-fold coverage-only baseline. REPAIRv1 and MCP-

ADAR1dd also showed enrichment above their respective baselines, indicating that natural ADAR substrate preferences remain informative across engineered constructs. In contrast, laboratory-evolved TadA enzymes have no corresponding endogenous human RNA-editing counterpart, preventing an analogous analysis.

RNA off-target preferences therefore appear to be partly inherited from the underlying deaminase and can persist across different editor designs and experimental conditions. However, endogenous editing provides only a partial starting point, and editor-specific measurements remain valuable for more accurate predictions. The central implication is that characterizing a deaminase can inform the assessment of multiple editors built around it, including variants engineered to reduce unintended RNA editing. This offers a basis for anticipating vulnerable RNA positions in new constructs while recognizing that their overall editing activity must still be measured experimentally.

### 3.3 Predicting editor-specific RNA off-target hotspot genes

Previous studies have shown that RNA off-target activity is unevenly distributed across the transcriptome, with certain genes and exons repeatedly exhibiting elevated editing levels [11]. We therefore investigated whether BE-RNAmap could identify genes particularly susceptible to unintended editing. We aggregated BE-RNAmap’s sequence- and structure-based position-level predictions, weighted by sequencing coverage, to generate ranked hotspot lists for each editor.

The predicted hotspot landscape revealed both shared and deaminase-specific patterns (Figure 6). Across 14 editor datasets, the highest-ranked genes formed distinct groups broadly corresponding to the enzymes responsible for editing. The clearest separation was between adenosine- and cytidine-targeting editors, which preferentially ranked different sets of genes. However, important differences also emerged between enzymes modifying the same nucleotide. TadA and ADAR-based editors shared many susceptible genes, yet differed in their relative preferences, with certain gene clusters ranked substantially higher by one enzyme class than the other. These findings suggest that hotspot susceptibility reflects more than the identity or abundance of the nucleotide being edited. The extent to which shared genomic or functional characteristics contribute to this overlap remains to be explored in future work.

**Figure 6:**
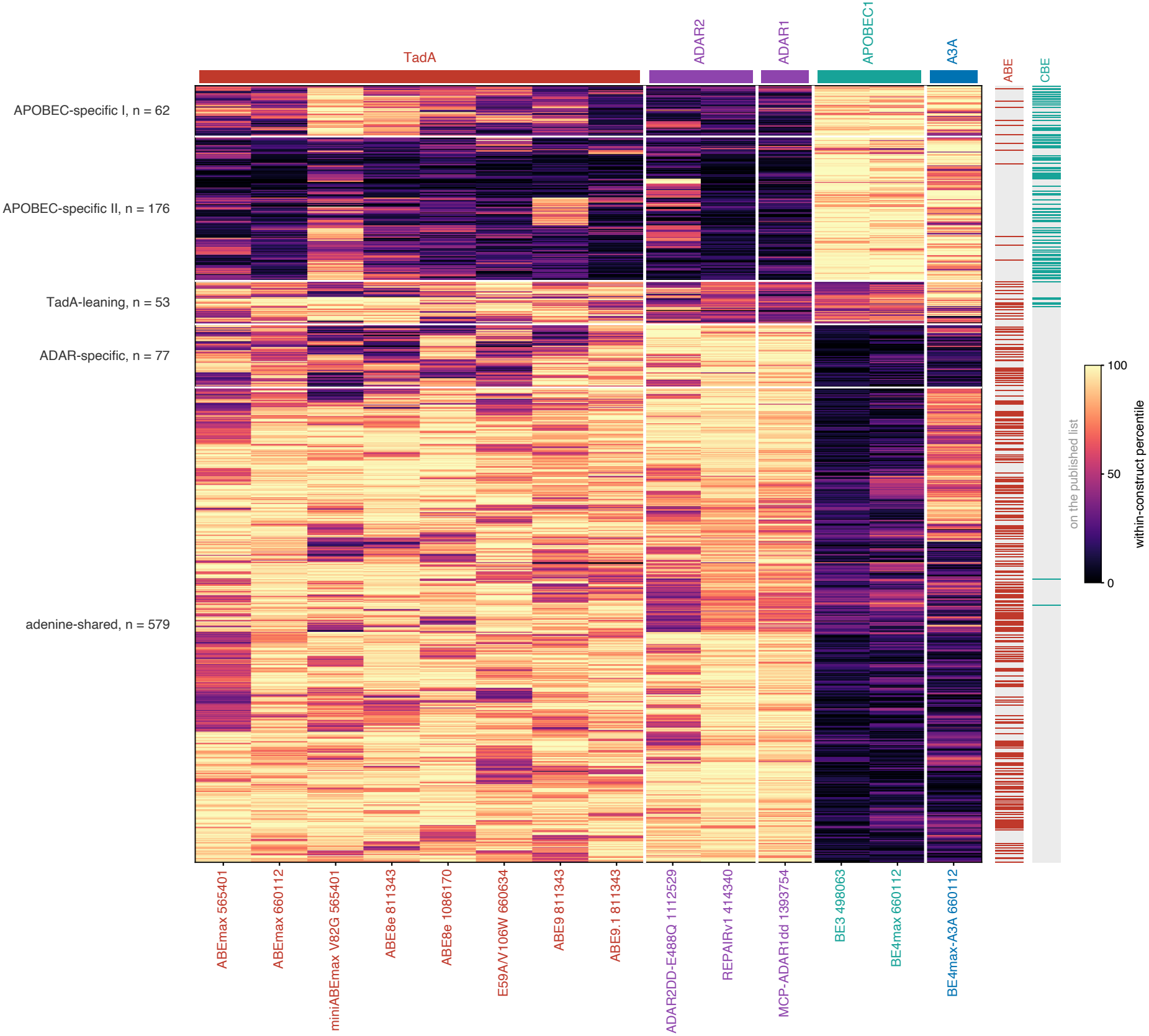
Predicted RNA off-target hotspot genes across fourteen editor datasets. Heatmap showing the predicted editing susceptibility of coding genes across constructs grouped by deaminase class. Each column represents one editor-study dataset, and each row represents a gene. Analysis was restricted to 9,309 genes with at least 20 covered target nucleotides in every construct. For each dataset, genes were ranked by their aggregated predicted susceptibility scores, and the top 1% were designated hotspots; the heatmap displays the union of these genes (947 genes), clustered by their predicted susceptibility profiles. Colours represent each gene’s percentile rank within its editor, allowing comparisons between constructs with different overall editing activity. The two columns on the right indicate genes previously identified as ABE or CBE off-target hotspots by Shmuel-Eidelman *et al.* [11]. **Alt text:** A heatmap shows 947 hotspot genes in rows and 14 editor datasets in columns. Light colours indicate high within-editor percentile ranks and dark colours indicate low ranks. Some clusters rank highly for APOBEC editors, while the largest ranks highly for both TadA and ADAR editors. Two columns on the right mark previously reported ABE and CBE hotspots.

To examine whether these differences could be explained by nucleotide composition, we analyzed 2,600 genes with comparable numbers of covered adenosines and cytidines. We compared the relative susceptibility of each gene to adenosine- versus cytidine-targeting editors, using percentile ranks to account for differences in overall editor activity. Predicted preferences agreed with observed editing patterns in 72% of genes, increasing to 90% among the 10% of genes with the largest predicted differences. This agreement persisted after accounting for residual nucleotide composition, gene length, and sequencing coverage, supporting deaminase-specific RNA susceptibility beyond the availability of target nucleotides.

We next assessed whether predicted gene rankings also recover the most highly edited genes within each editor class. Among genes in the highest predicted decile, 27% of ABE genes and 52% of CBE genes also ranked in the highest decile by observed editing index, compared with 10% expected by chance. Both exceeded coverage-based rankings. These findings indicate that BE-RNAmap captures both relative preferences between deaminase classes and susceptibility differences among genes targeted by the same class.

#### Agreement with previously reported RNA off-target hotspot genes

As an additional reference, we compared our predictions with the published RNA off-target hotspot lists of Shmuel-Eidelman *et al.* [11], derived from recurrence of editing across multiple experiments. Across the genes reported by Shmuel-Eidelman *et al.* [11], our measured editing indices were strongly correlated with the published values (Spearman’s *ρ* = 0.92 for both BE3 and ABEmax). Although their approach identifies genes repeatedly exceeding an editing threshold, rather than ranking genes by editing magnitude, the two analyses showed meaningful agreement (Figure 6; Supplementary Table S9). BE-RNAmap recovered 68% of their reported ABE hotspot genes and 51% of their CBE hotspot genes, exceeding both coverage-based rankings and random selection. The remaining differences likely reflect, at least in part, the distinct hotspot definitions: recurrent low-level editing and elevated aggregate editing activity need not identify identical genes.

The editor-specific gene rankings capture both shared and deaminase-specific patterns of RNA off-target susceptibility and provide a basis for prioritizing vulnerable transcripts for functional assessment.

### 3.4 Potential functional and clinical consequences of predicted RNA off-target editing

To assess the potential functional consequences of predicted RNA off-target editing, we annotated the substitutions each editor could introduce at high-susceptibility positions and compared their frequencies with sequence- and coverage-matched reference positions (Figure 7; Supplementary Table S8). These analyses assess possible functional liabilities rather than measured cellular harm. One direct prediction task concerned cytidine edits capable of generating premature stop codons.

**Figure 7:**
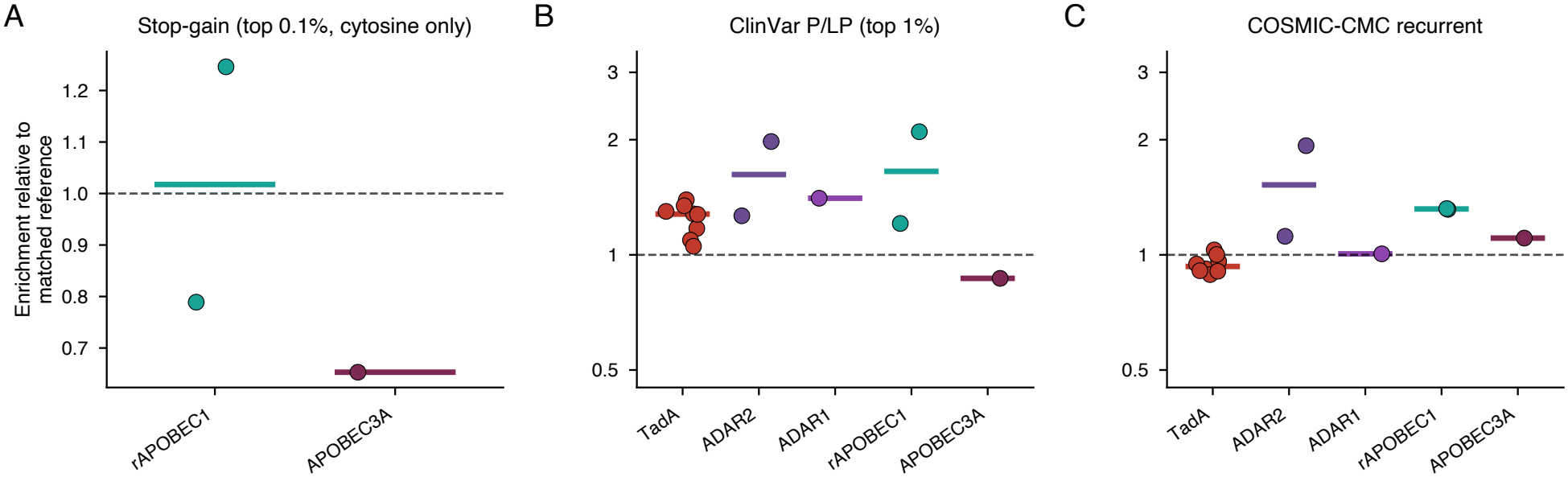
Potential functional and clinical consequences of predicted RNA off-target editing. *(A)* Relative frequency of stop-generating substitutions within the top 0.1% of predicted positions for cytidine editors. *(B)* Exact substitution matches to pathogenic or likely pathogenic ClinVar variants within the top 1% of predicted positions. *(C)* Overlap with recurrent somatic mutations reported in COSMIC within the top 1% of predicted positions. Enrichment is calculated relative to reference positions matched by local trinucleotide sequence and sequencing coverage. Points represent individual editor datasets, horizontal bars indicate deaminase-group medians, and dashed lines indicate an enrichment of one. Panels *(B)* and *(C)* use logarithmic vertical scales. **Alt text:** Three dot plots show enrichment relative to matched reference positions. In panel A, the point for stop-generating substitutions lies above the dashed reference line at one for BE3 and below it for BE4max and BE4max-A3A. Panels B and C show variation across editors in matches to pathogenic or likely pathogenic ClinVar variants and recurrent COSMIC mutations.

Among 458,288 eligible coding cytidines in the BE3 dataset, BE-RNAmap distinguished edited from unedited positions (AUROC 0.945; Supplementary Table S13). Within the full predicted top-0.1% panels, stop-generating substitutions showed a trend toward enrichment in BE3 (1.25-fold) and depletion in BE4max and BE4max-A3A (0.79- and 0.65-fold, respectively; Figure 7A).

Broader annotations revealed additional deaminase-specific differences. Several panels were enriched for exact matches to pathogenic or likely pathogenic ClinVar substitutions [29] (Figure 7B), while overlap with recurrent COSMIC mutations [32] was elevated for APOBEC- and ADAR2-based editors but generally not for TadA editors (Figure 7C). Additional analyses of missense substitutions, population variants and tumour-suppressor genes revealed varying associations across constructs (Supplementary Table S8). Predicted susceptibility can help prioritize potentially consequential RNA edits for further investigation, although the functional effects of transient RNA editing may differ from those of corresponding DNA variants.

### 3.5 Integrating sequence and predicted RNA structure improves off-target prediction

To investigate what makes RNA off-target susceptibility predictable, we compared BE-RNAmap with simple motif baselines and models using RNA-FM or predicted structure alone across all 14 editor datasets (Figure 8).

**Figure 8:**
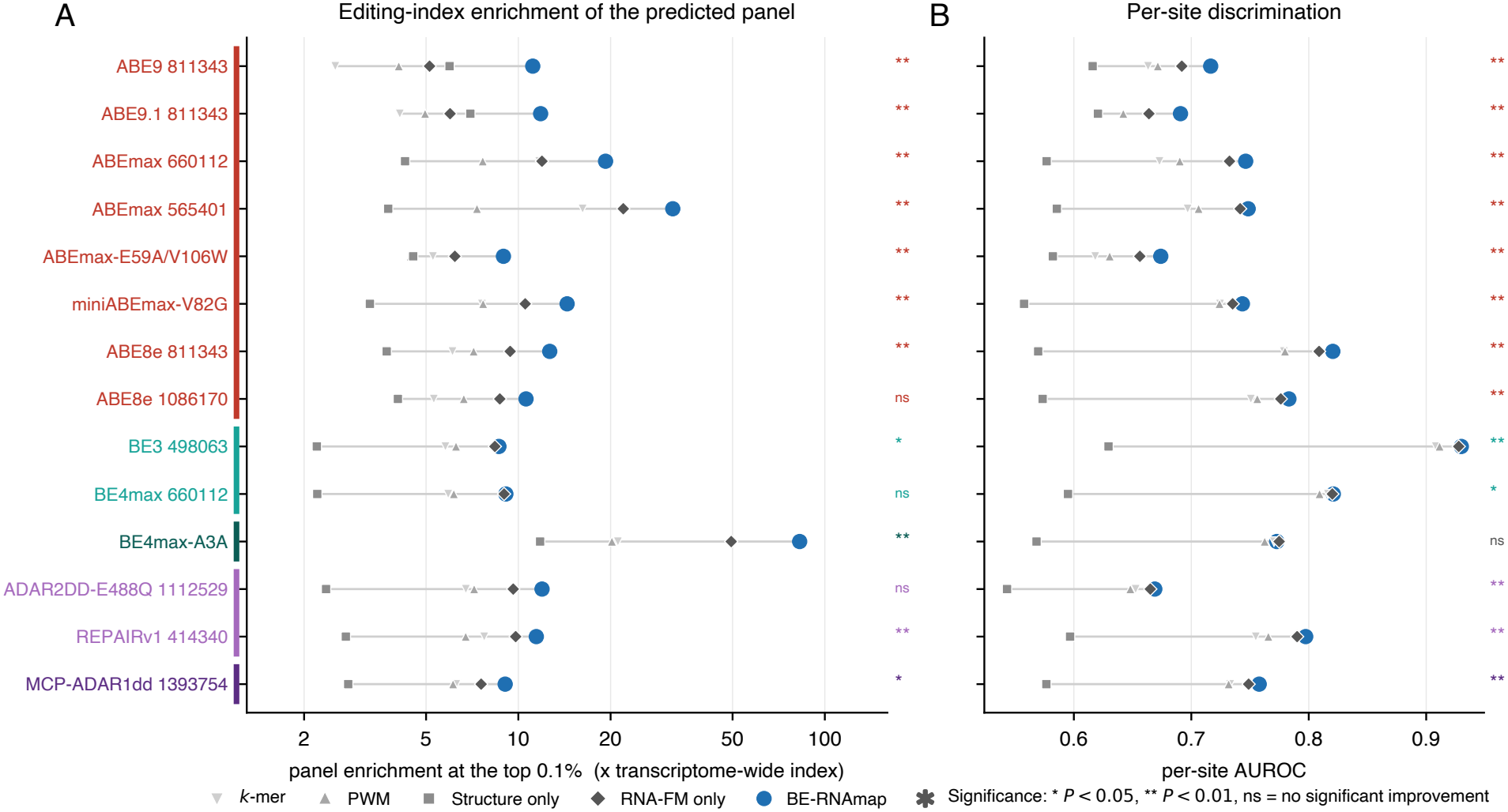
Contributions of RNA sequence and structure to off-target editing prediction. BE-RNAmap was compared with four alternative approaches across fourteen editor datasets: a sequence *k*-mer model, a position-weight matrix (PWM), a structure-only model, and a pretrained RNA language-model representation (RNA-FM). All approaches were evaluated using held-out-gene cross-validation. *(A)* Editing-index enrichment within the top 0.1% of predicted positions, relative to the transcriptome-wide index. *(B)* Per-position discrimination between edited and unedited positions, measured by area under the receiver operating characteristic curve (AUROC). Constructs are grouped by deaminase class. Asterisks indicate statistically significant improvements of BE-RNAmap over the strongest alternative model for each construct (*^∗^P <* 0.05, *^∗∗^P <* 0.01). “ns” indicates that BE-RNAmap did not significantly outperform the strongest alternative model. **Alt text:** Blue circles mark BE-RNAmap and grey symbols mark four alternative models. In panel A, BE-RNAmap has the highest editing-index enrichment in all 14 datasets. In panel B, it has the highest per-site AUROC in 13 datasets. RNA-FM alone has a slightly higher AUROC for BE4max-A3A.

Deaminase-specific sequence preferences were evident in motif analyses (Supplementary Figure S1), while model-independent structural comparisons revealed hairpin-loop enrichment for TadA and APOBEC editors and lower hairpin-loop representation for ADAR editors (Supplementary Table S6).

Sequence information provided the strongest individual predictive signal for most editors. RNA language-model representations [24] generally outperformed conventional sequence-motif approaches, suggesting that susceptibility depends on sequence context beyond simple nucleotide preferences.

RNA structure alone [25] showed limited per-site discrimination but still identified positions with elevated editing activity. This was particularly evident for the APOBEC3A-based editor, where structure alone achieved 11.8-fold enrichment, the highest among all constructs, consistent with its strong hairpin-loop preference. Structure alone also achieved the highest panel enrichment among individual baselines for ABE9 and ABE9.1, highlighting its varying contribution across deaminases. Combining these complementary features improved predicted-panel enrichment across all 14 datasets (Figure 8). BE-RNAmap achieved the highest editing-index enrichment in every dataset and higher per-site AUROC in 13 of 14 datasets. The exception was BE4max-A3A, for which RNA-FM alone achieved a slightly higher AUROC (0.7748 versus 0.7728; Supplementary Table S5).

Although the relative contributions of nucleotide sequence and predicted RNA structure varied among deaminases, integrating both improved the consistency of predictions across editors.

Additional analyses examined sensitivity to training settings and sequence similarity between held-out genes and the training set, showing broadly stable predictive performance and substantial discrimination even among the least similar genes (Supplementary Figures S3–S4).

## 4 Discussion

Base editors offer promising opportunities for precise genetic modification, but their unintended activity on cellular RNA remains an important safety concern. Previous studies have quantified RNA off-target activity and identified recurrent hotspots [6, 7, 11], while recent work has demonstrated the potential of language models to predict CBE-induced RNA off-target events and assess tissue-specific risk [16]. However, how RNA off-target susceptibility depends on deaminase identity and whether these biological preferences are conserved across related editors and independent studies have remained unclear. Here, we demonstrate that RNA off-target susceptibility follows learnable patterns strongly associated with deaminase identity. BE-RNAmap identifies positions with elevated editing activity across diverse editor constructs, and these preferences persist across independent studies and different editors carrying the same deaminase. This suggests that RNA off-target susceptibility is not merely an experimental outcome but reflects underlying molecular preferences that can be learned and transferred.

### RNA off-target susceptibility reflects intrinsic deaminase preferences

Deaminases recognize particular nucleotide sequences and structural contexts, influencing where they act on RNA. When incorporated into engineered editors, these enzymes may encounter a broader range of cellular transcripts, while retaining aspects of their substrate preferences. Our findings support this interpretation. Constructs sharing a deaminase preferentially edit similar RNA positions, whereas an unrelated enzyme substantially reduces predictive transfer, even when the target nucleotide remains unchanged. The distinction between APOBEC1 and APOBEC3A is particularly informative. Despite sharing cytidine deamination activity, their preferred RNA targets differ sufficiently that models trained on one perform poorly on the other. Thus, deaminase identity provides more specific information about off-target susceptibility than the nucleotide being modified. The comparison with the independently developed RNAOffScan models [16] reinforces this conclusion, with BE-RNAmap outperforming both published models on a previously unseen editor sharing the training deaminase, while neither approach identified enriched panels for a distinct deaminase. Although individual off-target editing events may be sparsely and inconsistently detected [8], their underlying RNA susceptibility can remain reproducible across experiments, allowing learned preferences to transfer between editors.

### Characterizing one editor can inform the assessment of others sharing the same deaminase

Our analyses show that substantial reductions in RNA editing do not necessarily eliminate predictable preferences for vulnerable positions. Notably, models trained on better-characterized related editors sometimes outperform models trained directly on low-activity variants, potentially because the latter provide insufficient editing signal for effective learning. These findings suggest that existing editor datasets could help anticipate residual off-target activity in newly engineered constructs without requiring their entire susceptibility landscape to be characterized independently. This highlights an important distinction between where an editor preferentially acts and how much editing it induces. The former appears to reflect deaminase-specific substrate preferences, whereas the latter also depends on construct design, catalytic activity, expression, and exposure. Consequently, two editors may share susceptible RNA positions while producing substantially different editing levels. This distinction is especially relevant when evaluating variants engineered to reduce RNA off-target activity: reduced overall activity does not necessarily imply that residual editing occurs at different positions. Conversely, accurately predicting susceptible sites does not establish the absolute editing burden or safety of a new construct, which must still be measured experimentally.

### Endogenous editing provides insight into the biological origin of these preferences

Some deaminases naturally modify cellular RNA, raising the possibility that their endogenous substrate preferences can help anticipate engineered off-target activity. We found that models trained exclusively on endogenous editing identified susceptible positions in engineered editors carrying the corresponding enzymes, without editor-specific training data. This was particularly evident for APOBEC-based editors, where matching the endogenous source enzyme was important for successful transfer.

However, endogenous editing provided only partial predictive information, with weaker and more variable transfer for ADAR-based editors. Natural enzymes operate within regulatory systems involving protein interactions, localization, and RNA accessibility, whereas engineered editors may contain modified catalytic domains expressed outside their normal context. These differences can influence which transcripts are encountered and modified. The laboratory-evolved TadA enzymes represent a distinct case, as they derive from a bacterial enzyme rather than an endogenous human RNA-editing enzyme. Together, these observations suggest that intrinsic enzyme preferences and cellular context jointly shape the observed editing landscape, with endogenous editing providing a useful but incomplete predictive starting point.

Sequence features provided the strongest individual predictive signal for most editors, but the value of predicted RNA structure varied among deaminases. Structural information was particularly useful for APOBEC3A and the ABE9 lineage, whereas no single representation performed best across all constructs. These results support integrating complementary RNA features without establishing the precise mechanisms of deaminase recognition.

### Predicting susceptible RNA positions could enable more focused safety assessment

Current characterization commonly relies on transcriptome-wide sequencing after editor exposure. Our results suggest that predicted high-susceptibility panels could guide targeted measurements, particularly when comparing related constructs or investigating residual activity in low-off-target variants. However, elevated editing within selected positions does not establish that a panel captures most transcriptome-wide activity or can replace comprehensive sequencing.

The model also enables prioritization according to potential biological consequences. Predicted susceptible positions include edits capable of introducing premature stop codons and changes corresponding to known pathogenic or cancer-associated variants. These associations differ between deaminases and constructs, suggesting that potential consequences depend on more than overall editing activity. Importantly, RNA edits are transient, and their biological impact depends on editing frequency, transcript abundance, protein function, and exposure duration. An RNA edit matching a pathogenic DNA variant does not necessarily reproduce the effect of a permanent genomic mutation. Our analyses therefore identify potential functional liabilities rather than demonstrating toxicity, providing candidates for subsequent experimental investigation.

Several limitations define the scope of these findings. Our analyses rely on published sequencing datasets, predominantly from HEK293T cells, and do not establish generalization across tissues with different transcript expression and regulatory environments. The model uses sequence and computationally predicted RNA structure rather than direct measurements of RNA folding, accessibility, or cellular cofactors, potentially missing important context-dependent effects. Furthermore, the principal evaluation focuses on covered coding positions and aggregate editing indices, leaving noncoding regions and some consequences of RNA processing less extensively characterized. Finally, retrospective cross-study validation does not replace prospective testing of newly engineered editors.

Future studies should evaluate predicted panels across additional cell types and previously uncharacterized constructs, alongside transcriptome-wide measurements and functional assays. Incorporating tissue-specific expression, experimentally informed RNA structure, and regulatory factors may further improve prediction. Such studies could also establish whether models trained on parent editors or endogenous deaminases reliably guide safety assessment before extensive experimental characterization. The principles identified here may also be relevant to the characterization of DNA off-target editing by base editors, although their applicability to DNA substrates remains to be established.

Overall, our findings establish RNA off-target susceptibility as a predictable and partially transferable property of deaminase activity. Distinguishing enzyme-specific substrate preferences from overall editing activity helps explain why related editors share susceptible RNA positions and may guide the assessment of residual off-target editing in newly engineered variants.

## Data Availability

All RNA-sequencing datasets analyzed in this study are publicly available from the NCBI Sequence Read Archive under accessions PRJNA414340, PRJNA498063, PRJNA565401, PRJNA660112, PRJNA660634, PRJNA811343, PRJNA1086170, PRJNA1112529 and PRJNA1393754. Dataset metadata and references are provided in Supplementary Table S12. External annotation resources are described in the Materials and Methods and Supplementary Methods.

Machine-readable aggregate results for the supplementary tables, together with summaries supporting the main figures, study metadata, a data dictionary and an inventory mapping each deposited file to the figures and tables it supports, are available at Zenodo (https://doi.org/10.5281/zenodo.25137527) under the Creative Commons Attribution 4.0 International licence [43].

The released BE-RNAmap software and accompanying documentation are available at https://github.com/shaharharel/BE-RNAmap and archived in Figshare (https://doi.org/10.6084/m9.figshare.35308438) under the MIT licence [44].

## Supplementary Data

Supplementary Data are available at NAR Online.

## Acknowledgements

ChatGPT (OpenAI, GPT-6.2) assisted with manuscript editing, language refinement and graphical abstract preparation. Claude Code (Anthropic, Claude Opus 5) assisted with code development. The authors reviewed and approved all AI-assisted content and code and take full responsibility for the final work.

## Author Contributions

Shahar Harel led the study, developed the computational methodology, performed the data processing and analyses, and wrote the manuscript. Elizabeth Berlin contributed to the study design, biological interpretation, and manuscript writing. Michelle Shmuel-Eidelman contributed to the biological interpretation and hotspot analysis. Gal Chechik and Erez Y. Levanon supervised the computational and biological aspects of the study, respectively, and contributed to its scientific direction. All authors reviewed and approved the final manuscript.

