## Supplementary Information for "Learning the RNA Off-Target Landscape of Base Editors"

This supplement provides additional methodological details (SM1 to SM9), supporting analyses (SR1 to SR7), and the associated supplementary figures and tables.

#### Supplementary Methods

##### SM1. RNA-seq datasets and processing

RNA-seq libraries were processed separately by study and editor construct. Treated libraries were pooled within each construct, and untreated libraries were pooled into study-specific controls, shared between constructs where one study reports several editors against one baseline (Supplementary Table S12).

Reads were aligned to hg38 using STAR [21] in paired-end or single-end mode according to the sequencing layout of each library. Two-pass mapping was disabled, and mismatch tags were included in the alignment output. Only uniquely mapped primary alignments were retained. Multi-mapping, duplicate, secondary, supplementary and quality-failed alignments were excluded. Editing was quantified directly from the alignments over the selected coding exons, in gene-sense orientation, without significance-based individual variant calling, so that low-frequency changes contribute to the aggregate index. Bases required base quality $\geq 30$ and alignments mapping quality $\geq 25$.

For paired-end sequencing, overlapping read mates were counted separately, such that both reads contributed to coverage and mismatch counts within overlapping regions. This increases recorded depth, although proportional increases in mismatch counts and coverage cancel in the editing index.

##### SM2. Strand assignment and extraction validation

The annotated strand of each host gene determined the expected nucleotide conversion, while library strandedness determined read inclusion. For each study, we selected the read-orientation convention yielding the strongest expected editing signal. In a validation analysis of 15 housekeeping genes in a representative library from PRJNA498063 (SRR8096277), the alternative convention reduced coding cytosine coverage by more than two orders of magnitude. Independent read-orientation analysis of the same library supported the selected convention (sense fraction 0.996). For PRJNA565401, the inferred strandedness was consistent with the deposited library preparation protocol (TruSeq dUTP, reverse-stranded). For the remaining studies, strand conventions were assigned based on the expected conversion index alone.

Editing measurements were validated by comparing the expected nucleotide conversion with an alternative mismatch channel within each sample and by comparing treated and untreated libraries (Supplementary Table S2). The alternative channel served as a control for alignment errors and background mismatches. For ADAR-derived editors, endogenous A-to-I RNA editing complicates the attribution of observed mismatches to the introduced editor. We therefore use the positive treated-minus-control difference as an estimate of editor-associated activity above endogenous background.

We further assessed mismatch specificity within the predicted panels by calculating enrichment for all three possible substitutions at each target nucleotide, using the same positions and sequencing coverage. For ADAR editors, the positive treated-minus-control editing-rate difference was applied separately to each mismatch channel.

##### SM3. Coding-position universe and annotation controls

Coding coordinates came from UCSC refGene [23]. One transcript per gene was selected by widest coding-sequence span, chromosomes were restricted to the 22 autosomes and the two sex chromosomes so that alternate and unplaced contigs are excluded, and only the coding-sequence intersection of each exon was used. Coding positions were eligible for scoring if their reference base matched the editor's target nucleotide in gene-sense orientation and treated coverage was $\geq 10$. Representations were generated once per covered coordinate and shared between constructs targeting the same nucleotide, so only coverage and editing labels are construct-specific.

The initial covered-position universe was defined independently of editing rates. Where two genes overlap, the reference annotation contributes the same coordinate twice: such rows are 1.07% to 1.20% of the scored universes and were retained. Because folds are grouped by gene, a duplicated coordinate could in principle be trained on under one gene and evaluated under another. In a subset of six datasets examined for this purpose, duplicated coordinates received identical out-of-fold predictions in five datasets. In BE3, 18% of duplicated coordinates received predictions from different models, representing 0.23% of all evaluated positions and 0.32% of the top-0.1% panel. Positions with treated editing rates $\geq 90\%$ were excluded from the evaluation universe, as described in Section 2.3. Where a binary label was needed, an editing rate $\geq 0.01$ defined a positive. Host-gene expression was approximated by total RNA-seq coverage, not by separate transcript quantification.

##### SM4. RNA representations and the BE-RNAmap architecture

Each candidate position is described by a 201-nucleotide genomic window centered on the target base and oriented along the annotated transcript. Windows are unspliced, so an inferred structure near an exon boundary need not match the mature transcript.

The pretrained RNA-FM encoder [24] (the released 12-layer checkpoint, final-layer token embeddings) was applied to the window; mean, maximum and standard-deviation pooling over the central 51 nucleotides together with the central-base embedding give four 640-dimensional vectors. The local feature vector concatenates the $\pm 10$-nucleotide one-hot encoding (84 features) with nine ViennaRNA loop descriptors (93 features in total).

The nine loop descriptors (whether the center is unpaired, loop size, distance to each loop end, position within the loop, nearby stem lengths and local unpaired fraction) are taken from a fold of the full 201-nucleotide window. The contact representation is taken from a fold of the central 101 nucleotides, read out over the central 51 positions as a $51 \times 51$ binary contact map.

BE-RNAmap represents the position as six modality tokens, each projected to 128 dimensions: the four RNA-FM summaries, the contact map after two convolutional layers (16 and 32 filters, compressed to 64 dimensions), and the combined local vector. With a learned class token these form seven tokens, fused by two pre-normalized transformer layers, each four-head self-attention at $d{=}128$ followed by a position-wise 128–256–128 feed-forward block, with residual connections and dropout 0.1, whose class-token output feeds a linear head (Supplementary Figure S2). Attention runs across modalities for one position, not across RNA nucleotides, and the representations depend only on reference sequence.

##### SM5. Model training, baselines and ablation protocols

Evaluation used five-fold cross-validation grouped by gene and stratified by the prevalence of positive labels, as defined in Supplementary Methods SM3. Fold assignments were generated once per dataset using a fixed random seed. All models within each construct were evaluated on the same gene-grouped folds and all eligible held-out positions.

Models were optimized with AdamW (learning rate $2 \times 10^{-3}$, weight decay $10^{-4}$) for 20 fixed epochs. Each training fold was capped at 400,000 positions. When a fold exceeded this limit, all positive positions were initially retained and negative positions were sampled without replacement to fill the remaining capacity or match the number of positives, whichever was greater, subject to availability. If the resulting set exceeded the cap, it was randomly shuffled and truncated to 400,000 positions. Sampling was performed once per fold before training. For the fourteen-dataset modality comparison in Supplementary Table S5, all methods used the same gene-grouped folds and evaluation positions, while the neural models additionally shared the training protocol and construct-specific prediction objective. Model architecture, hyperparameters and optimization settings were selected through preliminary experiments on ABEmax (PRJNA565401) and BE3 (PRJNA498063) and held fixed across the remaining datasets. For ADAR-based editors, focal classification was selected following a comparison with regression on ADAR2DD-E488Q and applied consistently to REPAIRv1 and MCP-ADAR1dd.

The pentanucleotide baseline assigned each position the unweighted mean editing rate of its sequence class estimated from the training folds. The position-weight matrix summed positional nucleotide log-odds within $\pm 10$ nucleotides of the target base. The structure-only model combined a convolutional representation of the predicted $51 \times 51$ contact map with the nine loop-geometry features. The RNA-FM-only model used a multilayer perceptron operating exclusively on the RNA-FM embedding of the target nucleotide.

Prediction objectives differ by editor class. For TadA and APOBEC constructs, BE-RNAmap and its single-modality neural baselines were fitted by regression on the transformed editing rate $\log(1 + 100r)$. For ADAR constructs, all neural models used focal classification ($\gamma=2$, $\alpha=0.25$) of the thresholded treated-minus-control difference, accounting for endogenous A-to-I editing.

#### SM6. Susceptibility panels and gene-level aggregation

Positions were ranked by out-of-fold model scores, with panels selected from the highest-ranked 0.1%, 0.5%, 1% and 5%. Panel enrichment was calculated as the observed editing index of the selected positions divided by that of the complete scored universe. This measures concentration of editing rate, not the proportion of all editing events captured. The same positions were evaluated in untreated controls where available; ADAR analyses used the clipped treated-minus-control editing-rate difference on both sides of the ratio. Control editing rates were set to zero at positions with fewer than 10 control reads, and negative treated-minus-control differences were truncated at zero. For ADAR2DD-E488Q, the construct with the lowest editor-associated editing index, 0.99% of positions had insufficient control coverage, accounting for 0.10% of total treated coverage. Negative differences were truncated at 1.68% of positions. Restricting the analysis to positions with at least 10 control reads yielded the same editing index (0.0205%).

Gene-level predictions were calculated as the coverage-weighted mean of site-level predictions across covered coding positions within each gene, $\left(\sum_i \hat{r}_i c_i\right)/\left(\sum_i c_i\right)$, where $c_i$ denotes sequencing coverage at position $i$. For regression models, predicted scores $s_i$ were transformed back to editing rates before aggregation using $\hat{r}_i = \left(e^{\max(s_i, 0)} - 1\right)/100$. For the three ADAR constructs the head is a classification propensity rather than a calibrated rate; its gene-level aggregate is a coverage-weighted mean propensity and is used as a ranking only, not as a predicted editing index.

Position-level prediction uses reference sequence and predicted structure only, with no coverage or expression input, but gene-level aggregation weights by measured coverage. Gene-level rankings were therefore restricted to genes covered in the analyzed RNA-seq datasets, comprising 12,272 genes for TadA-based editors, 15,122 for APOBEC-based editors and 12,716 for ADAR-based editors.

For comparisons between adenosine and cytidine-targeting editors, we selected genes with at least 50 covered positions of each target nucleotide and an absolute natural log ratio of their counts below 0.2, using mean counts across constructs within each class. To assess the association between predicted and observed differences in percentile ranks, we calculated Spearman's correlation between residuals from linear regressions adjusting for the log ratio of target nucleotide counts, the log of their sum and log mean sequencing coverage.

#### SM7. Cross-construct and RNA-editing reference transfer

Source-trained models were applied to target-editor positions without retraining or calibration on target measurements. To preserve gene-held-out evaluation, each target position was scored using a source model trained without the corresponding gene. Comparisons distinguished identical constructs across studies, related constructs sharing a deaminase lineage, and different deaminases acting on the same nucleotide; comparisons within one study share cell line, batch and preparation and are identified separately rather than counted as cross-study evidence. Transfer performance was evaluated against coverage-only rankings on the same positions and against models trained directly on the target construct.

For comparison with an existing RNA off-target prediction approach, both published RNAOffScan models (STL and SNL) [16] were evaluated using their released parameters, without additional training or calibration. All predictors were evaluated on identical eligible positions using the same outcome definitions. Continuous classifier scores were used to assess ranking performance. Based on the reported training-data provenance, neither RNAOffScan model was trained on the BE4max or BE4max-A3A evaluation study. The BE3 evaluation dataset originated from a study represented in the RNAOffScan training data, although the evaluated samples did not overlap with the reported training samples.

Additional source models were trained on published RNA-editing datasets associated with APOBEC1, APOBEC3A and ADAR enzymes (Supplementary Table S4). These datasets represent distinct species and cellular contexts, as detailed below. The APOBEC1 dataset contains 968 labeled positions from two mouse studies of Apobec1-dependent C-to-U editing, mostly in transcript $3'$ untranslated regions [12, 27], whereas the editors analyzed here carry rat APOBEC1 and are evaluated on human coding positions; only the 201-nucleotide window around each site enters the model, so no coordinate or ortholog mapping is involved. The ADAR dataset contains 59,458 positions over 11,620 genes derived from the REDIportal A-to-I catalogue with matched unedited adenosines [28].

The APOBEC3A catalogue comprised 10,349 positions compiled from four published studies (Supplementary Table S4). We excluded 3,523 positions overlapping the BE4max-A3A evaluation set to prevent direct overlap between training and evaluation coordinates. The resulting training dataset comprised 6,826 positions, including 2,086 edited sites. Cross-validation was grouped by gene for the ADAR reference dataset and by 1-Mb genomic regions for the APOBEC reference datasets, where matched negative positions lacked gene annotations. No target-editor editing labels were used to train these models.

#### SM8. Functional annotation and statistical analysis

Each candidate edit was converted to its strand-correct genomic reference-to-alternate substitution and matched to external resources at the exact nucleotide substitution, never by gene membership or proximity: ClinVar pathogenic and likely pathogenic alleles [29], gnomAD population variation [30, 31] and recurrent COSMIC Cancer Mutation Census variants [32]. ClinVar overlap was evaluated over all such alleles and again restricted to those with at least two-star review status.

External annotations were used at the following releases, all on GRCh38: ClinVar (July 2026 release), gnomAD v4.1 exomes, the COSMIC Cancer Gene Census and Cancer Mutation Census v104, AlphaMissense (hg38), and the UCSC phyloP 100-way conservation track (hg38). OncoKB had no specified release version and was accessed in 2026. The Cancer Mutation Census download is distributed under a GRCh37 label but contains both builds; the GRCh38 coordinates are the ones used.

Panel enrichment was defined as the ratio of the editing index within the predicted panel to that across all scored positions for the corresponding construct (SM6). Annotation enrichment was calculated as the ratio of annotation frequencies in the predicted panel and a reference set matched by local trinucleotide sequence and sequencing coverage. Gene-level analyses additionally accounted for host-gene expression and coding sequence length through matching.

Confidence intervals were estimated by gene-level bootstrap resampling to account for within-gene dependence among positions. Each replicate sampled genes with replacement, preserving the original number of genes and retaining all associated positions with their corresponding multiplicities. Model predictions were held fixed throughout resampling. For panel-based analyses, the top-ranked 0.1% of positions and the corresponding editing index were recalculated within each replicate, accounting for variability in both panel composition and editing activity. Paired model comparisons used identical bootstrap samples, with confidence intervals calculated from the distribution of paired differences.

Confidence intervals were defined by the 2.5th and 97.5th percentiles of the bootstrap distribution. Statistical significance and multiple-testing corrections were assessed separately for each analysis, as specified in the corresponding figure and table captions. The fourteen-dataset modality comparison uses 2,000 paired replicates against the strongest baseline for that construct in the full-data result, fixed before resampling, with a Holm correction across the fourteen comparisons; the panel intervals of Supplementary Table S1 use 2,000 replicates. Two analyses do not resample at all: the transfer from independent editing references reports the mean over its five training folds with the fold range, which is a spread over folds and not a confidence interval, and the expression-decile table reports the median over deciles and the weakest decile.

#### SM9. Optimization and sequence-similarity robustness analyses

To assess training stability, we independently retrained BE-RNAmap on all 14 editor datasets for 30 epochs, recording training and held-out AUROC across the five gene-grouped folds. We additionally varied batch size (512, 1,024, 2,048, 4,096 and 6,144) and learning rate (0.0005, 0.001, 0.002, 0.004 and 0.008), one parameter at a time, while retaining the original architecture, prediction objective, training cap and fold assignments. Eight alternative configurations were evaluated per dataset (112 additional runs), using pooled out-of-fold AUROC at epoch 20.

To assess generalization across sequence similarity, each held-out gene was compared with the genes in its corresponding training folds using two complementary measures. First, RNA-FM gene representations were obtained by averaging the 640-dimensional window-mean embeddings across covered positions, mean-centering across genes and applying L2 normalization. Similarity was defined as the maximum cosine similarity to a training gene. Second, we measured direct nucleotide-sequence similarity by comparing overlapping 13-nucleotide segments (13-mers) between genes. For each test gene, similarity was defined as the fraction of its distinct 13-mers shared with its most similar training gene. For both measures, genes were divided into similarity quintiles, and

AUROC was evaluated after matching sequencing-coverage deciles.

#### Supplementary Results

##### SR1. Editing enrichment and background controls

Supplementary Table S1 reports editing-index enrichment across all fourteen editor datasets and four panel sizes. Enrichment within the top 0.1% ranges from $8.6\times$ for BE3 to $82.8\times$ for BE4max-A3A. Matched untreated measurements generally show substantially lower activity within the same selected positions (top-0.1% control enrichment at or below about $2\times$ for the eleven DNA base editor datasets, but $6.2\times$ and $4.1\times$ for ADAR2DD-E488Q and REPAIRv1, whose host cells carry the same deaminase), supporting the association between the predicted panels and editor-induced editing.

Supplementary Table S2 provides an additional validation by comparing the expected nucleotide-conversion channel with the alternative conversion channel. Most constructs show clear enrichment of the expected conversion, although the magnitude varies considerably. For ADAR-based editors, endogenous A-to-I editing complicates attribution of the observed signal; these constructs are therefore evaluated using the increase in editing relative to matched untreated controls.

To further assess whether the predicted panels concentrate nonspecific sequencing or alignment errors, we examined alternative nucleotide substitutions at the same target bases within the top-ranked 0.1% of positions (Supplementary Table S14). Across all fourteen datasets, enrichment of the expected deamination channel was 4.8 to 110 times that of the strongest alternative mismatch channel. Alternative-channel enrichment remained at or below 2.47-fold, supporting the specificity of the predicted panels for deamination-associated editing.

##### SR2. Deaminase specificity and cross-construct transfer

Supplementary Tables S10 and S11 provide complementary assessments of RNA editing preferences across constructs. Supplementary Table S10 evaluates whether a model trained on one editor predicts susceptible positions in another, whereas Supplementary Table S11 quantifies agreement between experimentally observed editing patterns independently of model predictions.

These comparisons distinguish reproducibility across independent studies, transfer between related editor constructs, and differences between deaminases acting on the same nucleotide. BE3 and BE4max-A3A shared 17.3% of their observed top-0.1% editing panels, representing a 177-fold enrichment over the coverage-matched permutation expectation. Despite this overlap, the BE3-trained model performed poorly when transferred to BE4max-A3A (AUROC 0.639), with an editing index in the predicted top-0.1% panel of only 0.56 times the transcriptome-wide average. This difference illustrates that observed site overlap does not necessarily imply transferable substrate preferences. The coverage-matched permutation controls for sequencing depth but does not isolate enzyme identity from other shared experimental factors.

Supplementary Table S15 presents the comparison with both published RNAOffScan models across the three cytidine editor datasets. BE-RNAmap achieved higher panel enrichment and per-site discrimination in the independent-study APOBEC1 comparison. Higher performance was also observed in the BE3 comparison, although this dataset originated from a study represented in the RNAOffScan training data. For the APOBEC3A-based editor, all transferred models exhibited panel enrichment below the coverage-only baseline.

To validate the RNAOffScan implementation, we evaluated the released SNL model on balanced classification datasets reconstructed from APOBEC1-based editor experiments. Classification accuracy ranged from 0.715 to 0.780 across the evaluated settings, compared with 0.726 reported in the original study [16].

#### SR3. Transfer from independent deaminase editing references

Supplementary Table S3 evaluates models trained on separate RNA-editing reference datasets associated with APOBEC1, APOBEC3A and ADAR enzymes. These models were applied to engineered editors without training on their target editing measurements. Performance is compared with coverage-only rankings and models trained directly on the corresponding editor.

Across the six matched deaminase-editor pairs, enrichment exceeded the corresponding coverage-only baseline in 29 of 30 model evaluations. The sole exception was one APOBEC3A model (2.33-fold versus 2.45-fold). In contrast, all five evaluations of the mismatched APOBEC1-to-APOBEC3A control yielded enrichment below both the coverage-only baseline and the transcriptome-wide editing index, supporting the importance of enzyme-specific preferences. Transfer relative to the coverage-only baseline was strongest for APOBEC1-based editors, while results for ADAR editors were more variable. Supplementary Table S4 documents the source datasets and filtering used to construct the training sets.

#### SR4. Sequence and structural determinants of RNA editing

Supplementary Figure S1 and Supplementary Tables S5 and S6 examine which RNA features contribute to editing susceptibility. Supplementary Figure S1 shows that predicted high-susceptibility positions recover characteristic local nucleotide preferences, while Supplementary Table S6 demonstrates that simple sequence-context rankings already provide substantial predictive information.

RNA structural preferences differ between deaminase classes. Among the most highly edited positions, TadA- and APOBEC-based editors exhibit enrichment in predicted hairpin loops relative to sequence- and coverage-matched positions, including substantial enrichment for the APOBEC3A-based editor, consistent with previously reported structural preferences of APOBEC3A [13, 37]. In contrast, ADAR editors showed lower hairpin-loop representation relative to matched backgrounds, consistent with their preference for double-stranded RNA contexts. These model-independent observations support distinct structural associations between enzyme classes, although predicted RNA folding does not establish the molecular mechanism of substrate recognition.

The modality comparisons in Supplementary Table S5 show that combining RNA representations generally improves predictive performance, with construct-specific exceptions.

#### SR5. Hotspot rankings and comparison with published references

Supplementary Table S7 examines whether the predicted susceptibility signal persists across different host-gene expression levels. Editing-index enrichment remains elevated within all evaluated expression deciles, indicating that predictions contain information beyond differences in sequencing coverage. The accompanying conservation analysis shows only weak associations between model scores and evolutionary conservation.

Supplementary Table S9 compares predicted gene rankings with the recurrence-based hotspot lists of Shmuel-Eidelman et al. [11]. BE-RNAmap recovers 68.3% of the reported ABE hotspot genes and 50.7% of the CBE hotspots, exceeding the corresponding coverage-based rankings. The measured editing indices from the two analyses show strong rank agreement (Spearman $\rho \approx 0.92$). Because the published hotspot definition emphasizes recurrence across experiments rather than editing magnitude, these lists are used as a reference for comparison rather than independent ground truth.

#### SR6. Potential functional consequences of predicted RNA editing

We examined whether predicted high-susceptibility positions coincide with nucleotide changes having potential functional consequences. In BE3, the cytidine editor with the highest overall RNA editing index, BE-RNAmap distinguished edited from unedited cytidines capable of generating premature stop codons (AUROC 0.945). Performance exceeded that of RNA-FM alone (0.941), the position-weight matrix (0.923), the $k$-mer model (0.812) and the structure-only model (0.641), supporting the ability of BE-RNAmap to prioritize potentially consequential RNA edits (Supplementary Table S13).

Supplementary Table S8 provides the construct-level analysis of stop-generating and missense substitutions, predicted pathogenicity, overlap with clinically annotated variants, and cancer-associated mutations. These associations differ across deaminases and are not uniformly related to overall editing activity. They identify potentially consequential RNA modifications for subsequent experimental investigation, rather than establishing direct effects on protein function or cellular toxicity.

#### SR7. Robustness to training settings and sequence similarity

Extended training experiments showed that held-out discrimination generally stabilized around the 20-epoch training budget, with no consistent benefit from longer training (Supplementary Figure S3). Across 14 datasets, perturbing learning rate and batch size produced a median AUROC range of 0.012, although individual constructs showed greater sensitivity to some settings (Supplementary Figure S3B).

We next examined whether performance depended on the similarity of held-out genes to the training set (Supplementary Figure S4). RNA-FM similarity showed a modest positive association with performance: the most similar quintile outperformed the least similar in 13 of 14 datasets, with a median AUROC difference of only 0.014. In contrast, direct nucleotide 13-mer similarity showed no positive trend across the 14 datasets (median difference $-0.008$). Predictive discrimination therefore remained broadly stable across sequence-similarity levels, supporting generalization beyond closely related training sequences.

### Supplementary Figures and Tables

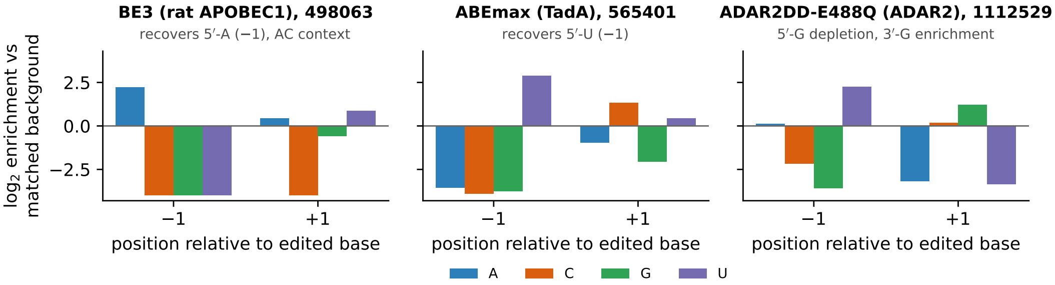


Figure S1: **Predicted high-susceptibility RNA positions recover characteristic deaminase sequence preferences.** Enrichment of nucleotides immediately upstream ($-1$) and downstream ($+1$) of the edited position within the top 0.1% of BE-RNAmap-ranked positions, relative to a sequencing-coverage-matched background. Each panel represents a single construct: BE3 (rat APOBEC1, PRJNA498063), ABEmax (TadA, PRJNA565401) and ADAR2DD-E488Q (ADAR2, PRJNA1112529). Bars represent $\log_2$ enrichment of each nucleotide (A, C, G, U), calculated from held-out-gene predictions. Positive values indicate overrepresentation and negative values depletion relative to background. Values are clipped at $\pm 4$ for visualization; near-zero frequencies of non-adenosine nucleotides at position $-1$ in the APOBEC panel produce off-scale negative values.

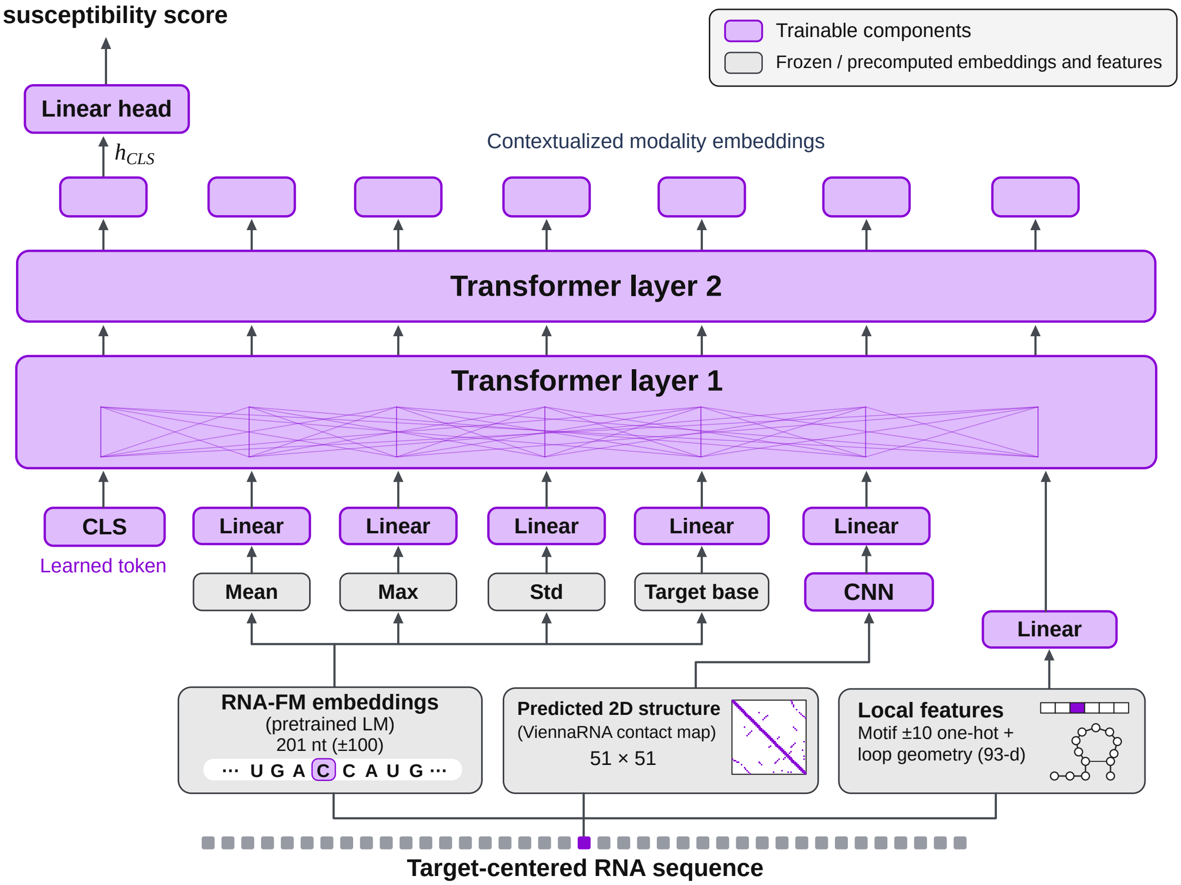


Figure S2: **Architecture of BE-RNAmap for predicting RNA off-target susceptibility.** A 201-nucleotide sequence centered on the target position is represented through three complementary inputs. Pretrained RNA-FM embeddings are summarized by mean, maximum and standard-deviation pooling over the central 51 nucleotides, together with the embedding of the target nucleotide. A convolutional neural network (CNN) encodes the predicted $51 \times 51$ base-pair contact map. Local features combine one-hot encoding of the surrounding sequence with nine descriptors of RNA loop geometry. The six resulting representations are projected into 128-dimensional tokens and combined with a learned classification (CLS) token. Two transformer layers integrate information across this set of tokens without positional encoding, and a linear head maps the final CLS representation to a position-specific susceptibility score. Purple denotes trainable components and grey denotes frozen or precomputed embeddings and features.

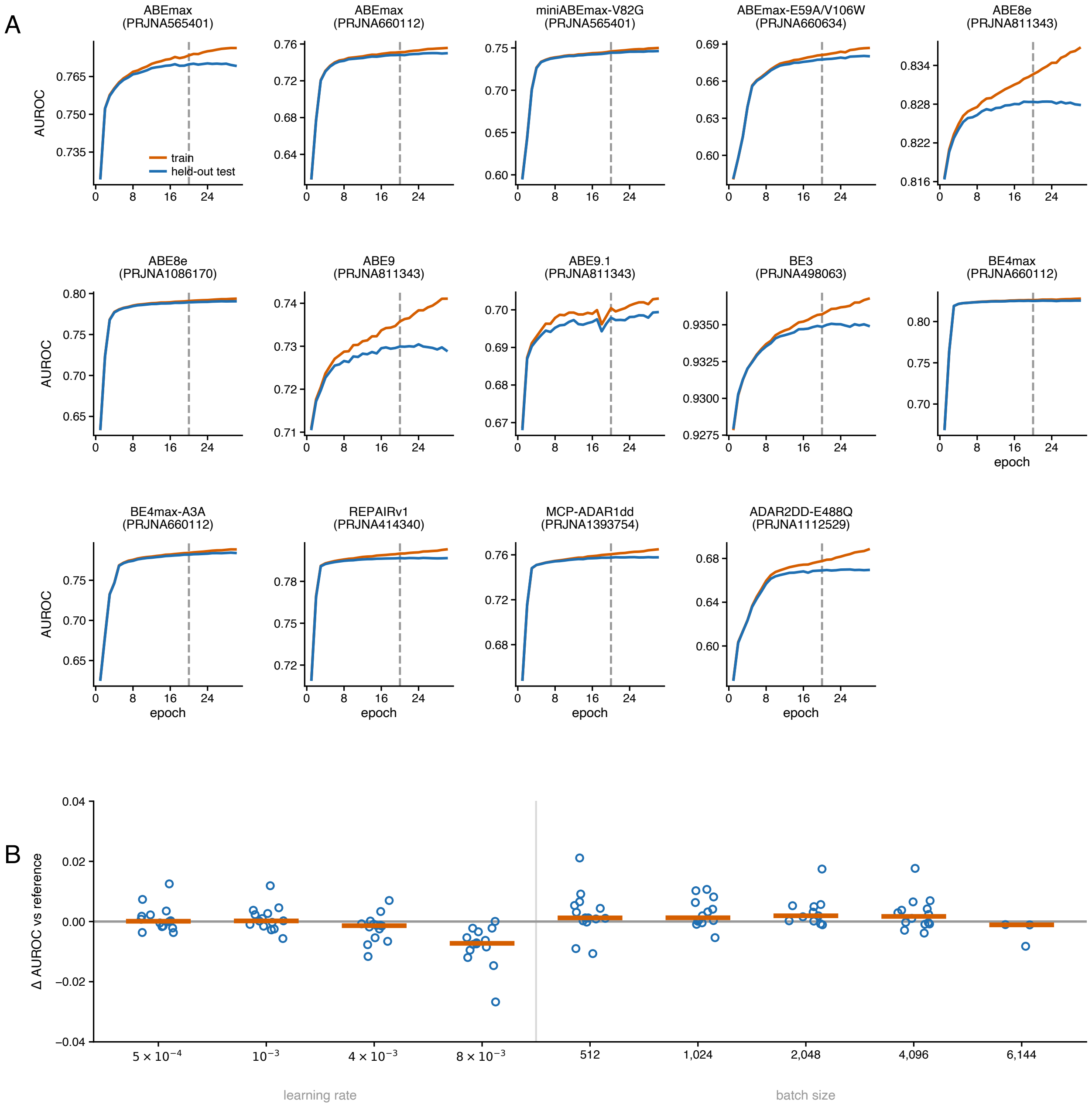


Figure S3: **Optimization robustness across fourteen editor datasets.** (A) Training dynamics. Training and held-out AUROC during independent 30-epoch retraining runs of BE-RNAmap. Each curve shows the mean across five gene-grouped test folds. The dashed vertical line marks the fixed 20-epoch budget used for the reported models. (B) Hyper-parameter sensitivity. Change in pooled out-of-fold AUROC at epoch 20 when learning rate or batch size is perturbed one parameter at a time, relative to each dataset's own reference configuration. Each open circle is one dataset and each horizontal bar the median across datasets, over 112 additional runs in total. The horizontal line at zero is the reference configuration. Aggregate robustness statistics are provided in the accompanying research-data archive.

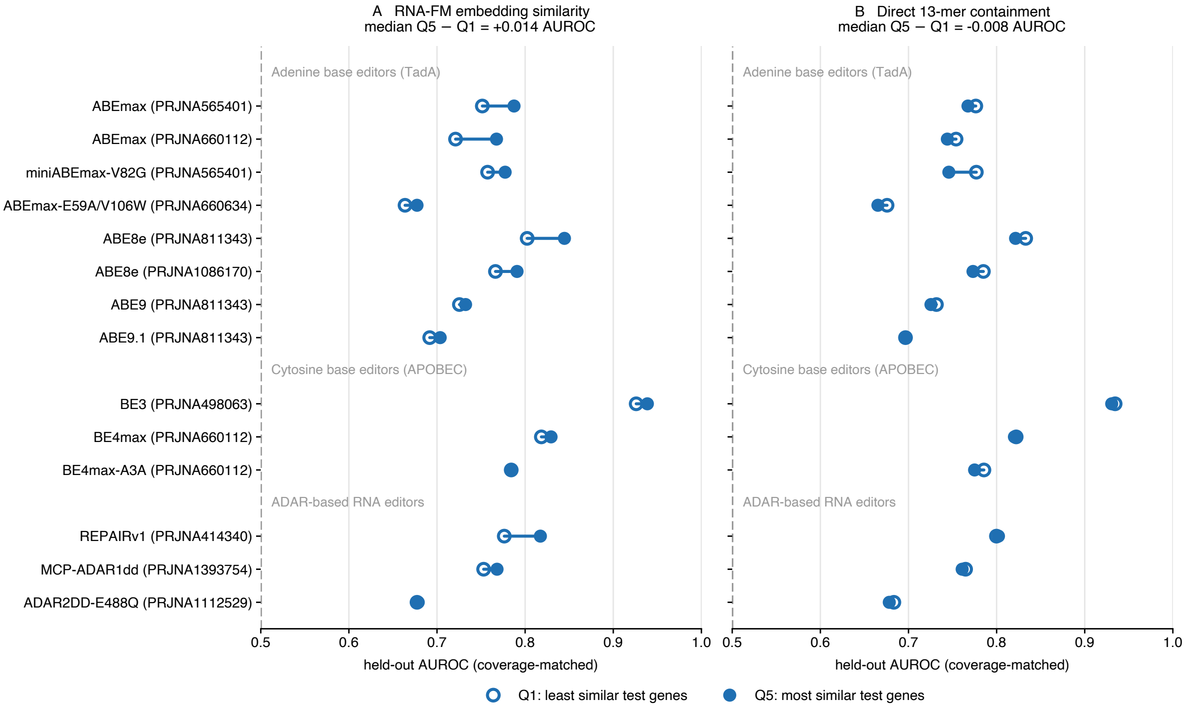


Figure S4: **Predictive performance across train–test sequence similarity.** Held-out AUROC across all 14 editor datasets, stratified by similarity to the nearest training gene. (A) Cosine similarity between gene-level RNA-FM representations. (B) Direct nucleotide-sequence similarity measured by approximate canonical 13-mer containment. Open and filled circles indicate the least similar (Q1) and most similar (Q5) gene quintiles, respectively. Connected points show the difference in performance between these groups. AUROC was calculated after matching sequencing-coverage deciles, and the dashed vertical line indicates chance-level performance (0.5). Panel headings report the median $Q5 - Q1$ difference across datasets. All analyses used gene-held-out predictions without retraining.

Table S1: **Editing-index enrichment within predicted high-susceptibility panels across fourteen editor datasets.** Coding RNA positions were ranked using held-out-gene BE-RNAmap predictions, and panels were selected from the top 0.1%, 0.5%, 1% and 5% of positions for each construct. The table reports the number of selected positions, observed editing index, and enrichment relative to the construct's complete covered coding-position universe. Editing indices and enrichment at the same positions in matched untreated samples are shown as background controls; for the three PRJNA811343 constructs that reference is the study's Cas9n-P2A-GFP sample. For ADAR-based editors the reported editor-associated index is calculated from the positive treated-minus-control editing-rate difference, to account for endogenous RNA editing. All fourteen top-0.1% panels, highlighted in bold, showed significant enrichment, with the lower bound of each 95% gene-block bootstrap confidence interval (2,000 replicates) exceeding one. Rows are grouped by editor chemistry, and each group header gives the editor type and deaminase, the construct and its study accession, and the construct's global editing index over its complete scored universe. miniABEmax-V82G (SECURE-ABE) and ABEmax-E59A/V106W ($\text{ABEmax}^{\text{AW}}$) are previously engineered low-RNA-off-target variants, evaluated against their respective study-specific controls.

| Top-$K$% | # sites | Editing index | Control index | Enrichment vs global | Control enr. |
| --- | --- | --- | --- | --- | --- |
| **ABE (TadA)** ABEmax, PRJNA565401 *global index* 0.480% | | | | | |
| 0.1 | 5,059 | 15.316% | 0.0146% | **31.91**× | 0.71× |
| 0.5 | 25,296 | 6.975% | 0.0157% | 14.53× | 0.77× |
| 1.0 | 50,592 | 5.228% | 0.0138% | 10.89× | 0.68× |
| 5.0 | 252,960 | 2.785% | 0.0160% | 5.80× | 0.78× |
| **ABE (TadA)** ABEmax, PRJNA660112 *global index* 1.078% | | | | | |
| 0.1 | 4,472 | 20.767% | 0.0271% | **19.26**× | 1.51× |
| 0.5 | 22,361 | 11.912% | 0.0153% | 11.05× | 0.85× |
| 1.0 | 44,723 | 9.714% | 0.0135% | 9.01× | 0.75× |
| 5.0 | 223,617 | 5.878% | 0.0140% | 5.45× | 0.78× |
| **ABE (TadA)** ABE8e, PRJNA811343 *global index* 2.750% | | | | | |
| 0.1 | 3,735 | 34.818% | 0.0208% | **12.66**× | 0.97× |
| 0.5 | 18,679 | 26.261% | 0.0199% | 9.55× | 0.93× |
| 1.0 | 37,358 | 23.031% | 0.0183% | 8.37× | 0.86× |
| 5.0 | 186,790 | 15.877% | 0.0197% | 5.77× | 0.92× |
| **ABE (TadA)** ABE8e, PRJNA1086170 *global index* 0.625% | | | | | |
| 0.1 | 4,691 | 6.625% | 0.0172% | **10.60**× | 0.48× |
| 0.5 | 23,457 | 5.261% | 0.0232% | 8.41× | 0.65× |
| 1.0 | 46,915 | 4.736% | 0.0226% | 7.57× | 0.63× |
| 5.0 | 234,575 | 3.287% | 0.0253% | 5.26× | 0.70× |
| **ABE (TadA)** ABE9, PRJNA811343 *global index* 0.255% | | | | | |
| 0.1 | 3,763 | 2.843% | 0.0411% | **11.14**× | 1.92× |
| 0.5 | 18,818 | 1.946% | 0.0302% | 7.63× | 1.41× |
| 1.0 | 37,637 | 1.575% | 0.0270% | 6.17× | 1.26× |
| 5.0 | 188,189 | 0.924% | 0.0243% | 3.62× | 1.13× |
| **ABE (TadA)** ABE9.1, PRJNA811343 *global index* 0.119% | | | | | |
| 0.1 | 3,557 | 1.409% | 0.0347% | **11.82**× | 1.62× |
| 0.5 | 17,787 | 0.945% | 0.0286% | 7.93× | 1.34× |
| 1.0 | 35,575 | 0.764% | 0.0263% | 6.41× | 1.23× |
| 5.0 | 177,879 | 0.427% | 0.0224% | 3.58× | 1.05× |

*continued on next page*

*Supplementary Table S1, continued.*

| Top-$K$% | # sites | Editing index | Control index | Enrichment vs global | Control enr. |
|---|---|---|---|---|---|
| **ABE (TadA)** miniABEmax-V82G (SECURE), PRJNA565401 *global index* 0.0776% | | | | | |
| 0.1 | 4,982 | 1.120% | 0.0111% | **14.43**× | 0.54× |
| 0.5 | 24,911 | 0.759% | 0.0135% | 9.78× | 0.66× |
| 1.0 | 49,823 | 0.647% | 0.0152% | 8.33× | 0.74× |
| 5.0 | 249,117 | 0.418% | 0.0163% | 5.39× | 0.80× |
| **ABE (TadA)** ABEmax-E59A/V106W ($ABEmax^{AW}$), PRJNA660634 *global index* 0.177% | | | | | |
| 0.1 | 3,782 | 1.587% | 0.0160% | **8.94**× | 0.86× |
| 0.5 | 18,912 | 1.100% | 0.0162% | 6.20× | 0.87× |
| 1.0 | 37,825 | 0.953% | 0.0145% | 5.37× | 0.78× |
| 5.0 | 189,127 | 0.599% | 0.0154% | 3.37× | 0.83× |
| **CBE (rat APOBEC1)** BE3, PRJNA498063 *global index* 1.940% | | | | | |
| 0.1 | 6,262 | 16.764% | 0.0329% | **8.64**× | 1.06× |
| 0.5 | 31,311 | 14.744% | 0.0306% | 7.60× | 0.99× |
| 1.0 | 62,622 | 13.715% | 0.0335% | 7.07× | 1.08× |
| 5.0 | 313,113 | 10.469% | 0.0343% | 5.40× | 1.11× |
| **CBE (rat APOBEC1)** BE4max, PRJNA660112 *global index* 0.271% | | | | | |
| 0.1 | 4,152 | 2.468% | 0.0322% | **9.11**× | 0.98× |
| 0.5 | 20,762 | 2.087% | 0.0394% | 7.70× | 1.20× |
| 1.0 | 41,525 | 1.928% | 0.0767% | 7.11× | 2.34× |
| 5.0 | 207,629 | 1.447% | 0.0393% | 5.34× | 1.20× |
| **CBE (human APOBEC3A)** BE4max-A3A(Y130F), PRJNA660112 *global index* 0.110% | | | | | |
| 0.1 | 4,889 | 9.063% | 0.0324% | **82.77**× | 0.99× |
| 0.5 | 24,449 | 3.709% | 0.0518% | 33.87× | 1.58× |
| 1.0 | 48,898 | 2.502% | 0.0461% | 22.85× | 1.41× |
| 5.0 | 244,491 | 1.010% | 0.0313% | 9.22× | 0.95× |
| **ADAR (ADAR2dd)** REPAIRv1, PRJNA414340 *global index* 0.413% | | | | | |
| 0.1 | 5,654 | 4.722% | 0.1327% | **11.45**× | 4.14× |
| 0.5 | 28,271 | 3.693% | 0.0643% | 8.95× | 2.01× |
| 1.0 | 56,543 | 3.267% | 0.0578% | 7.92× | 1.80× |
| 5.0 | 282,716 | 2.199% | 0.0458% | 5.33× | 1.43× |
| **ADAR (ADAR1dd)** MCP-ADAR1dd, PRJNA1393754 *global index* 0.474% | | | | | |
| 0.1 | 5,670 | 4.297% | 0.0352% | **9.06**× | 1.03× |
| 0.5 | 28,354 | 3.345% | 0.0438% | 7.05× | 1.28× |
| 1.0 | 56,709 | 2.929% | 0.0419% | 6.17× | 1.23× |
| 5.0 | 283,545 | 2.117% | 0.0413% | 4.46× | 1.21× |
| **ADAR (ADAR2dd)** ADAR2DD-E488Q, PRJNA1112529 *global index* 0.0205% | | | | | |
| 0.1 | 5,312 | 0.245% | 0.1153% | **11.95**× | 6.17× |
| 0.5 | 26,563 | 0.192% | 0.0645% | 9.34× | 3.45× |
| 1.0 | 53,126 | 0.145% | 0.0502% | 7.06× | 2.69× |
| 5.0 | 265,631 | 0.088% | 0.0401% | 4.27× | 2.14× |

Table S2: **Validation of RNA editing measurements using expected and alternative nucleotide-conversion channels.** For eight representative editor constructs, the observed coding-region editing index was calculated for the nucleotide conversion expected from the deaminase (on-channel) and for the alternative conversion type (off-channel). TadA- and ADAR-based editors were evaluated using A-to-G mismatches, whereas APOBEC-based editors were evaluated using C-to-T mismatches in transcript orientation. The on/off ratio quantifies the relative abundance of the expected editing signal. Editor-associated activity was additionally assessed against matched untreated samples: treated-to-control ratios are reported for DNA base editors, while ADAR editors are evaluated using editing-index enrichment calculated from the treated-minus-control difference. Channel-specific indices were calculated over coding positions with treated coverage $\geq 10$ reads before applying model-specific eligibility filters. For PRJNA811343, positions additionally required $\geq 10$ reads in the matched control.

| Construct | Study | Deaminase family | On-channel index (%) | Off-channel index (%) | On/off ratio | Editor-specific validation |
|---|---|---|---:|---:|---:|---|
| *DNA base editors (TadA and APOBEC)* | | | | | | |
| CBE (BE3) | PRJNA498063 | APOBEC1 | 2.02 | 0.03 | 65× | 46× vs. control |
| ABE (ABEmax) | PRJNA565401 | TadA | 0.49 | 0.05 | 10.8× | 15.3× vs. control |
| ABE (ABE8e) | PRJNA811343 | TadA | 1.48 | 0.02 | 75.2× | 43× vs. control |
| ABE (ABE9) | PRJNA811343 | TadA | 0.15 | 0.02 | 7.4× | 4.5× vs. control |
| ABE (ABE9.1) | PRJNA811343 | TadA | 0.08 | 0.02 | 3.5× | 2.3× vs. control |
| *RNA base editors (ADAR)* | | | | | | |
| MCP-ADAR1dd | PRJNA1393754 | ADAR1 | 0.49 | 0.06 | 8.8× | 9.0× delta enr. |
| REPAIRv1 | PRJNA414340 | ADAR2 | 0.44 | 0.05 | 8.4× | 11.4× delta enr. |
| ADAR2DD-E488Q | PRJNA1112529 | ADAR2 | 0.04 | 0.04 | 0.9× | 11.9× delta enr. |

Table S3: **Transfer of endogenous RNA editing models to engineered editors without editor-specific training.** Models trained exclusively on endogenous APOBEC1, APOBEC3A or ADAR editing data were applied to the corresponding engineered editors without target-specific fitting or calibration. Endogenous-model performance is reported as the editing-index enrichment within the top 0.1% of ranked positions. Each result is compared with a coverage-only ranking (Cov. only) and with a BE-RNAmap model trained directly on the target editor (Target-tr.). Enrichment was calculated relative to the global editing index across all eligible positions for each construct, with a value of 1 indicating no enrichment. For ADAR editors, enrichment was evaluated using the positive treated-minus-control editing-rate difference to account for endogenous editing. AUROC measures site-level editing discrimination. The bold row represents the enzyme-specificity control, in which the model trained on mouse APOBEC1 editing data was applied to the same BE4max-A3A positions evaluated with the matched APOBEC3A model. Source datasets were partitioned into five folds grouped by gene for ADAR and by 1-Mb genomic regions for APOBEC1 and APOBEC3A. Each model was trained on four folds and evaluated on the complete target-editor dataset. Enrichment is reported as the mean across the five fitted models, with the range in brackets. AUROC values represent the corresponding means. TadA editors have no corresponding endogenous human RNA-editing enzyme and are therefore not evaluated here.

| Construct (enzyme) | Endo. source | Endo. @0.1% | Cov. only | Target-tr. | AUROC |
| --- | --- | --- | --- | --- | --- |
| BE3 (rAPOBEC1) | Mouse APOBEC1 | 4.89× [4.37, 5.51] | 0.64× | 8.64× | 0.764 |
| BE4max (rAPOBEC1) | Mouse APOBEC1 | 4.17× [3.63, 4.68] | 1.41× | 9.11× | 0.691 |
| BE4max-A3A (APOBEC3A) | Human APOBEC3A | 4.19× [2.33, 6.93] | 2.45× | 82.77× | 0.624 |
| **BE4max-A3A (APOBEC3A)** | **Mouse APOBEC1 (mismatched)** | 0.61× [0.45, 0.81] | 2.45× | 82.77× | 0.541 |
| ADAR2DD-E488Q (ADAR2) | REDIportal | 4.07× [2.85, 5.04] | 1.87× | 11.95× | 0.552 |
| REPAIRv1 (ADAR2) | REDIportal | 1.51× [1.12, 1.88] | 0.94× | 11.45× | 0.542 |
| MCP-ADAR1dd (ADAR1) | REDIportal | 1.96× [1.25, 2.77] | 1.23× | 9.06× | 0.602 |

Table S4: **Endogenous RNA editing catalogues used to fit the three transfer models.** Each transfer model is fitted on a published compilation of editing sites attributed to one enzyme, with matched unedited positions of the same base as negatives, and is then applied to the engineered editors carrying that enzyme without any fitting on editor data (Supplementary Table S3). The APOBEC3A catalogue was compiled from four studies. To prevent overlap between training and evaluation coordinates, 3,523 positions shared with the BE4max-A3A evaluation set were excluded before training. Site counts reflect unique genomic positions following sequence-window extraction and deduplication. The sources differ in species and in expression context, and are therefore used as independent editing references rather than as a uniform endogenous resource: the APOBEC1 sites come from two mouse studies of Apobec1-dependent editing, largely in transcript $3'$ untranslated regions, whereas the editors scored here carry rat APOBEC1 and are evaluated on human coding positions.

| Source study | Enzyme | Edited sites | Matched unedited | Total positions |
| --- | --- | ---: | ---: | ---: |
| *Mouse APOBEC1 training data for BE3 and BE4max* | | | | |
| Rosenberg et al. 2011 [12],<br>Blanc et al. 2014 [27] | mouse APOBEC1 | 484 | 484 | 968 |
| *APOBEC3A model, applied to BE4max-A3A(Y130F)* | | | | |
| Asaoka et al. 2019 [45] | APOBEC3A | 4,933 | 4,880 | |
| Alqassim et al. 2021 [46] | APOBEC3A | 128 | 157 | |
| Shmuel-Eidelman et al. 2026 [11] | APOBEC3A | 120 | 145 | |
| Sharma et al. 2015 [13] | APOBEC3A | 6 | 5 | |
| compiled catalogue | | 5,174 | 5,175 | 10,349 |
| after removing universe positions | | 2,086 | 4,740 | 6,826 |
| *ADAR model, applied to REPAIRv1, MCP-ADAR1dd and ADAR2DD-E488Q* | | | | |
| REDIportal [28] | ADAR1, ADAR2 | 29,889 | 29,569 | 59,458 |

Table S5: **Comparison of RNA sequence and structural representations for off-target prediction across fourteen editor datasets.** BE-RNAmap was compared with four alternative approaches: a pentanucleotide $k$-mer model based on unweighted mean editing rates, a position-weight matrix (PWM), a structure-only model and an RNA-FM-only model. All models were evaluated using identical five-fold gene-held-out partitions across the full set of eligible positions for each construct. The neural models shared optimization settings, training budgets and construct-specific prediction objectives (Supplementary Methods SM5). Performance is reported as editing-index enrichment within the top 0.1% of predicted positions, with 95% gene-block bootstrap confidence intervals, and site-level AUROC. Asterisks indicate statistically significant improvements over the strongest alternative model for each construct, assessed using paired gene-block bootstrap (2,000 replicates) with Holm correction across constructs ($P < 0.05$ for one asterisk and $P < 0.01$ for two asterisks). Bold indicates the highest point estimate for each metric within each dataset.

| Construct (family) | Model | Enr. @0.1% [95% CI] | AUROC |
| --- | --- | --- | --- |
| *ABEmax (565401) (TadA)* | | | |
| | $k$-mer | 16.21× [13.67, 18.80] | 0.6969 |
| | PWM | 7.33× [6.60, 8.07] | 0.7062 |
| | Structure only | 3.76× [3.44, 4.09] | 0.5855 |
| | RNA-FM only | 22.00× [19.33, 24.89] | 0.7416 |
| | BE-RNAmap | **31.91**$\times^{**}$ [28.68, 35.38] | **0.7484**$^{**}$ |
| *ABEmax (660112) (TadA)* | | | |
| | $k$-mer | 11.70× [9.94, 13.65] | 0.6729 |
| | PWM | 7.66× [6.80, 8.51] | 0.6902 |
| | Structure only | 4.27× [3.59, 5.13] | 0.5768 |
| | RNA-FM only | 11.94× [11.12, 12.81] | 0.7325 |
| | BE-RNAmap | **19.26**$\times^{**}$ [17.57, 21.10] | **0.7463**$^{**}$ |
| *ABE8e (811343) (TadA)* | | | |
| | $k$-mer | 6.10× [5.84, 6.43] | 0.7788 |
| | PWM | 7.15× [6.79, 7.55] | 0.7798 |
| | Structure only | 3.72× [3.42, 4.08] | 0.5696 |
| | RNA-FM only | 9.40× [9.02, 9.81] | 0.8088 |
| | BE-RNAmap | **12.66**$\times^{**}$ [11.99, 13.28] | **0.8205**$^{**}$ |
| *ABE8e (1086170) (TadA)* | | | |
| | $k$-mer | 5.30× [4.54, 6.14] | 0.7507 |
| | PWM | 6.64× [6.02, 7.28] | 0.7562 |
| | Structure only | 4.05× [3.13, 5.13] | 0.5734 |
| | RNA-FM only | 8.70× [7.71, 9.90] | 0.7762 |
| | BE-RNAmap | **10.60**× [9.43, 12.10] | **0.7831**$^{**}$ |
| *ABE9 (811343) (TadA)* | | | |
| | $k$-mer | 2.53× [2.14, 3.16] | 0.6632 |
| | PWM | 4.07× [3.50, 4.75] | 0.6715 |
| | Structure only | 5.96× [4.99, 7.25] | 0.6160 |
| | RNA-FM only | 5.13× [4.34, 6.07] | 0.6919 |
| | BE-RNAmap | **11.14**$\times^{**}$ [10.07, 12.26] | **0.7165**$^{**}$ |
| *ABE9.1 (811343) (TadA)* | | | |
| | $k$-mer | 4.11× [2.95, 5.44] | 0.6208 |
| | PWM | 4.96× [4.07, 6.17] | 0.6421 |
| | Structure only | 6.97× [5.77, 8.35] | 0.6205 |
| | RNA-FM only | 5.99× [4.81, 7.65] | 0.6639 |
| | BE-RNAmap | **11.82**$\times^{**}$ [10.16, 13.35] | **0.6908**$^{**}$ |

*continued on next page*

*Supplementary Table S5, continued.*

| Construct (family) | Model | Enr. @0.1% [95% CI] | AUROC |
|---|---|---|---|
| *miniABEmax-V82G (TadA)* | | | |
| | $k$-mer | 7.61× [6.94, 8.29] | 0.7245 |
| | PWM | 7.67× [6.85, 8.61] | 0.7240 |
| | Structure only | 3.28× [2.67, 4.05] | 0.5576 |
| | RNA-FM only | 10.53× [9.37, 11.84] | 0.7352 |
| | BE-RNAmap | **14.43**×$^{**}$ [13.21, 15.87] | **0.7435**$^{**}$ |
| *ABEmax-E59A/V106W (TadA)* | | | |
| | $k$-mer | 5.27× [3.97, 6.59] | 0.6182 |
| | PWM | 4.46× [3.93, 5.06] | 0.6305 |
| | Structure only | 4.54× [3.96, 5.18] | 0.5821 |
| | RNA-FM only | 6.21× [5.28, 7.56] | 0.6562 |
| | BE-RNAmap | **8.94**×$^{**}$ [8.14, 10.00] | **0.6740**$^{**}$ |
| *BE3 (498063) (rAPOBEC1)* | | | |
| | $k$-mer | 5.78× [5.53, 5.91] | 0.9082 |
| | PWM | 6.26× [6.08, 6.46] | 0.9114 |
| | Structure only | 2.20× [2.03, 2.38] | 0.6295 |
| | RNA-FM only | 8.38× [8.16, 8.62] | 0.9277 |
| | BE-RNAmap | **8.64**×$^{*}$ [8.39, 8.88] | **0.9299**$^{**}$ |
| *BE4max (660112) (rAPOBEC1)* | | | |
| | $k$-mer | 5.91× [5.39, 6.47] | 0.8163 |
| | PWM | 6.16× [5.74, 6.62] | 0.8092 |
| | Structure only | 2.21× [1.83, 2.66] | 0.5950 |
| | RNA-FM only | 8.99× [8.37, 9.57] | 0.8201 |
| | BE-RNAmap | **9.11**× [8.34, 9.95] | **0.8209**$^{*}$ |
| *BE4max-A3A (APOBEC3A)* | | | |
| | $k$-mer | 21.13× [13.38, 30.12] | 0.7704 |
| | PWM | 20.20× [16.27, 25.04] | 0.7625 |
| | Structure only | 11.78× [8.39, 16.44] | 0.5682 |
| | RNA-FM only | 49.50× [37.87, 63.17] | **0.7748** |
| | BE-RNAmap | **82.77**×$^{**}$ [66.80, 99.37] | 0.7728 |
| *ADAR2DD-E488Q (ADAR2)* | | | |
| | $k$-mer | 6.74× [5.51, 7.81] | 0.6526 |
| | PWM | 7.18× [6.15, 8.50] | 0.6481 |
| | Structure only | 2.36× [1.81, 3.05] | 0.5431 |
| | RNA-FM only | 9.62× [8.18, 11.66] | 0.6651 |
| | BE-RNAmap | **11.95**× [9.35, 15.51] | **0.6689**$^{**}$ |
| *REPAIRv1 (ADAR2)* | | | |
| | $k$-mer | 7.74× [7.25, 8.33] | 0.7549 |
| | PWM | 6.73× [6.20, 7.26] | 0.7656 |
| | Structure only | 2.74× [2.36, 3.15] | 0.5968 |
| | RNA-FM only | 9.80× [9.22, 10.44] | 0.7901 |
| | BE-RNAmap | **11.45**×$^{**}$ [10.72, 12.19] | **0.7974**$^{**}$ |

*continued on next page*

*Supplementary Table S5, continued.*

| Construct (family) | Model | Enr. @0.1% [95% CI] | AUROC |
|---|---|---|---|
| *MCP-ADAR1dd (ADAR1)* | | | |
| | $k$-mer | 6.27× [5.82, 6.82] | 0.7331 |
| | PWM | 6.12× [5.64, 6.64] | 0.7318 |
| | Structure only | 2.79× [2.24, 3.52] | 0.5766 |
| | RNA-FM only | 7.56× [6.93, 8.18] | 0.7488 |
| | BE-RNAmap | **9.06**×$^{*}$ [8.02, 10.17] | **0.7578**$^{**}$ |

Table S6: **Local sequence preferences and hairpin-loop enrichment across fourteen editor datasets.** Analyses were performed using coding positions with sequencing coverage $\geq 10$, retaining one observation per genomic coordinate. **Sequence context:** Positions were ranked by the coverage-weighted editing index of their pentanucleotide class estimated from the training folds. Global editing indices and BE-RNAmap enrichment within the top 0.1% are reported for comparison from Supplementary Tables S1 and S5, respectively, which use the full set of eligible positions. The preferred trinucleotide context is also reported. **Structure:** The 3,000 positions with the highest observed editing rates were folded in an 81-nt window and classified by RNA structural context. Hairpin enrichment represents the proportion of hairpin-loop positions relative to a background of 3,000 positions matched by trinucleotide sequence and sequencing coverage, with 95% confidence intervals. For ADAR editors, all measurements use the positive treated-minus-control editing-rate difference to account for endogenous editing.

| Construct (study) | Global index | Top context | Pentanuc. @0.1% | BE-RNAmap @0.1% | Hairpin enr. | 95% interval |
|---|---|---|---|---|---|---|
| *Cytosine: human APOBEC3A* | | | | | | |
| BE4max-A3A(Y130F) (660112) | 0.110% | **TCG** | 12.95× | 82.77× | 1.96 | [1.81, 2.13] |
| *Cytosine: rat APOBEC1* | | | | | | |
| BE3 (498063) | 1.940% | **ACT** | 5.71× | 8.64× | 1.51 | [1.39, 1.64] |
| BE4max (660112) | 0.271% | **ACT** | 5.61× | 9.11× | 1.21 | [1.11, 1.32] |
| *Adenine: engineered TadA* | | | | | | |
| ABEmax (565401) | 0.480% | **TAC** | 15.54× | 31.91× | 1.69 | [1.58, 1.81] |
| ABEmax (660112) | 1.078% | **TAC** | 11.66× | 19.26× | 1.74 | [1.62, 1.86] |
| ABE8e (811343) | 2.750% | **TAC** | 6.14× | 12.66× | 2.20 | [2.06, 2.35] |
| ABE8e (1086170) | 0.625% | **TAC** | 4.81× | 10.60× | 1.59 | [1.48, 1.70] |
| ABE9 (811343) | 0.255% | **TAC** | 2.32× | 11.14× | 1.85 | [1.73, 1.98] |
| ABE9.1 (811343) | 0.119% | **AAC** | 4.08× | 11.82× | 1.57 | [1.46, 1.68] |
| miniABEmax-V82G (565401) | 0.078% | **TAT** | 6.42× | 14.43× | 1.30 | [1.21, 1.39] |
| ABEmax-E59A/V106W (660634) | 0.177% | **TAC** | 4.76× | 8.94× | 1.55 | [1.45, 1.67] |
| *Adenine: human ADAR* | | | | | | |
| ADAR2DD-E488Q (1112529) | 0.021% | **TAG** | 2.51× | 11.95× | 0.92 | [0.84, 1.00] |
| MCP-ADAR1dd (1393754) | 0.474% | **TAG** | 6.25× | 9.06× | 0.67 | [0.61, 0.74] |
| REPAIRv1 (414340) | 0.413% | **TAG** | 7.62× | 11.45× | 0.86 | [0.79, 0.94] |

Table S7: **Editing susceptibility remains predictable across host-gene expression levels.** Covered RNA positions were stratified into deciles according to host-gene expression, approximated by RNA-sequencing coverage. Within each decile, positions were ranked by BE-RNAmap and editing-index enrichment was evaluated at the top 0.1%, 0.5% and 1% of predictions. Values show the median enrichment across deciles, with the minimum decile enrichment in brackets. The final column reports the partial Spearman correlation between predicted susceptibility and evolutionary conservation (phyloP) after accounting for sequencing coverage. Results are presented for representative cytidine, adenosine and ADAR-based editors.

| | Within-decile index enrichment (median [min]) | | | phyloP |
| --- | --- | --- | --- | --- |
| Construct | top 0.1% | top 0.5% | top 1% | partial-$\rho$ |
| BE3 (498063) | 11.3× [9.85] | 9.3× [8.6] | 8.6× [7.9] | 0.065 |
| ABEmax (565401) | 36.5× [32.9] | 17.0× [15.9] | 12.4× [11.9] | 0.028 |
| ADAR2DD-E488Q (1112529) | 12.83× [10.12] | 9.55× [6.25] | 7.49× [6.21] | −0.12 |

Table S8: **Predicted functional, clinical and cancer-associated consequences of RNA off-target editing across fourteen editor datasets.** Values represent fold enrichment relative to matched reference sets, except for the editing index and AlphaMissense scores. Reference positions were drawn from the same scored universe and matched by trinucleotide sequence and sequencing coverage decile. Tumour-suppressor analyses used non-driver genes matched by expression and coding sequence length. Stop-generating and missense substitutions were evaluated within the top 0.1% of ranked positions, while ClinVar pathogenic or likely pathogenic variants, common gnomAD variants (allele frequency $\geq 1\%$), tumour-suppressor burden and recurrent COSMIC Cancer Mutation Census variants were evaluated within the top 1%. AlphaMissense values represent mean predicted pathogenicity scores for the highest-ranked 10% of missense positions and their matched reference positions (panel/null). Asterisks indicate enrichment or depletion for which the nominal 95% gene-block bootstrap confidence interval excludes 1. Stop-generating changes are not applicable to the A-to-I editors.

| Construct | Index (%) | Stop 0.1% | Missense 0.1% | AlphaMis. panel/null | ClinVar top 1% | gnomAD common | TSG OncoKB/CGC | CMC recurrent |
| --- | --- | --- | --- | --- | --- | --- | --- | --- |
| *TadA (engineered, adenine)* | | | | | | | | |
| ABE8e 811343 | 2.750 | – | 1.10 | 0.39/0.35 | 1.30 | 0.59* | 1.00/1.04 | 1.03 |
| ABEmax 660112 | 1.078 | – | 1.06 | 0.38/0.33 | 1.28 | 0.81 | 1.06*/1.04 | 0.92* |
| ABE8e 1086170 | 0.625 | – | 1.09 | 0.38/0.33 | 1.17 | 1.03 | 1.05/1.04 | 0.89* |
| ABEmax 565401 | 0.480 | – | 1.06 | 0.38/0.33 | 1.39* | 1.05 | 1.04/1.02 | 0.95 |
| ABE9 811343 | 0.255 | – | 1.10 | 0.32/0.30 | 1.09 | 0.61* | 1.03/1.01 | 0.91 |
| ABEmax-E59A/V106W | 0.177 | – | 1.10 | 0.38/0.33 | 1.34* | 0.60* | 1.07*/1.03 | 0.96 |
| ABE9.1 811343 | 0.119 | – | 1.08 | 0.29/0.28 | 1.28 | 1.04 | 1.01/1.01 | 0.91 |
| miniABEmax-V82G | 0.078 | – | 1.00 | 0.37/0.37 | 1.05 | 1.05 | 1.01/0.99 | 1.00 |
| *ADAR2 (adenine)* | | | | | | | | |
| REPAIRv1 414340 | 0.413 | – | 0.92 | 0.27/0.27 | 1.26 | 2.32* | 1.05/1.02 | 1.12* |
| ADAR2DD-E488Q 1112529 | 0.021 | – | 0.71 | 0.28/0.28 | 1.98* | 2.85* | 1.00/0.99 | 1.93* |
| *ADAR1 (adenine)* | | | | | | | | |
| MCP-ADAR1dd 1393754 | 0.474 | – | 1.01 | 0.26/0.27 | 1.41 | 1.23 | 1.06*/1.04 | 1.01 |
| *rat APOBEC1 (cytosine)* | | | | | | | | |
| BE3 498063 | 1.940 | 1.25 | 0.98 | 0.40/0.37 | 2.10* | 1.04 | 1.02/1.06 | 1.31* |
| BE4max 660112 | 0.271 | 0.79 | 1.12 | 0.43/0.37 | 1.21 | 0.92 | 1.17*/1.27* | 1.32* |
| *human APOBEC3A (cytosine)* | | | | | | | | |
| BE4max-A3A 660112 | 0.110 | 0.65 | 0.57 | 0.37/0.37 | 0.87* | 1.12 | 1.02/1.04 | 1.11* |

Table S9: **Agreement between BE-RNAmap gene rankings and published RNA off-target hotspot lists.** Predicted per-gene rankings were compared with the recurrence-based ABE and CBE hotspot gene lists of Shmuel-Eidelman et al. [11], which are built from 79 ABE and 40 CBE runs including studies not used here. For each editor the model selected the same number of genes as the published list, from the same evaluated candidates, and the table reports how many published hotspot genes that selection contains (Shared), as a percentage of the published list (Model). Two references select the same number of genes on the same candidates: a ranking by sequencing coverage alone (Coverage) and an unranked draw (Chance). The final column reports the Spearman correlation between gene-level editing indices calculated in this study and those reported by Shmuel-Eidelman *et al.* [11]. Published hotspots were defined by the recurrence of editing above a specified threshold across experiments and were used as an external reference for evaluating predicted gene rankings.

| Editor | Published hotspot genes | Shared | Model % | Coverage % | Chance % | Index agreement (Spearman) |
|---|---|---|---|---|---|---|
| CBE (BE3, 498063) | 1,243 | **630** | **50.7%** | 39.3% | 26.4% | +0.92 |
| ABE (ABEmax, 565401) | 2,811 | **1,921** | **68.3%** | 60.8% | 52.2% | +0.92 |

Table S10: **Cross-construct prediction of RNA off-target susceptibility.** Selected comparisons from Figure 3 are presented. Models trained on one construct were evaluated on another without retraining or recalibration, using held-out-gene predictions. Match indicates the relationship between the two constructs. Transfer performance is compared with the target-trained model and a coverage-only baseline on the intersection of eligible positions shared by the source and target constructs. Panel enr., Own-panel enr. and Cov. enr. denote the editing-index enrichment within the top-ranked 0.1% of positions selected by the respective approaches. Relative enr. expresses transferred panel enrichment as a percentage of target-trained panel enrichment. The exclusion criteria described in Section 2.3 were applied to both constructs.

| Model trained on | Predicted construct | Match | $n$ | Transfer AUROC | Coverage AUROC | Own-model AUROC | Panel enr. | Own-panel enr. | Relative enr. | Cov. enr. |
|---|---|---|---|---|---|---|---|---|---|---|
| ABEmax 565401 | ABEmax 660112 | Same construct | 4.45M | **0.7317** | 0.6283 | 0.7466 | 20.96× | 18.92× | 111% | 1.49× |
| ABE8e 811343 | ABE8e 1086170 | Same construct | 3.55M | **0.7949** | 0.5709 | 0.7919 | 11.94× | 10.62× | 112% | 1.84× |
| ABEmax 565401 | ABE8e 1086170 | Same deaminase | 4.67M | **0.7353** | 0.6128 | 0.7834 | 5.47× | 10.58× | 52% | 1.85× |
| ABE8e 811343 | ABEmax 660112 | Same deaminase | 3.55M | **0.7049** | 0.5984 | 0.7513 | 10.61× | 19.30× | 55% | 1.49× |
| ABEmax 565401 | ABEmax-E59A/V106W 660634 | Parent construct | 3.76M | 0.6568 | 0.6307 | 0.6743 | 10.31× | 8.64× | 119% | 1.12× |
| ABEmax 660112 | ABEmax-E59A/V106W 660634 | Parent construct | 3.69M | 0.6629 | 0.6276 | 0.6742 | 10.45× | 8.64× | 121% | 1.12× |
| ABE8e 811343 | ABEmax-E59A/V106W 660634 | Same deaminase | 3.27M | 0.6094 | 0.6142 | 0.6748 | 7.10× | 8.88× | 80% | 1.15× |
| BE3 498063 | BE4max 660112 | Same deaminase | 4.13M | **0.8178** | 0.6148 | 0.8211 | 8.84× | 9.14× | 97% | 1.42× |
| BE3 498063 | BE4max-A3A 660112 | Cross deaminase | 4.86M | 0.6394 | 0.5316 | 0.7732 | **0.56**× | 83.20× | 1% | 2.52× |
| ABEmax 565401 | miniABEmax-V82G 565401 | Parent construct | 4.96M | 0.7228 | 0.4506 | 0.7438 | 4.43× | 14.47× | 31% | 0.73× |

Table S11: **Observed RNA editing hotspot overlap between editor constructs.** Pairwise comparisons were performed using experimentally measured RNA editing, independently of BE-RNAmap predictions. Gene-level agreement is quantified by a coverage-stratified Mantel–Haenszel odds ratio for shared top-decile hotspot genes. Nucleotide-level agreement is evaluated as the percentage of shared positions between the top 0.1% observed editing panels, selected from positions covered in both constructs after excluding high-rate probable germline mismatches. The final column reports the fold enrichment of observed nucleotide-level overlap relative to that expected under coverage-matched permutations. Match names how the two constructs are related. [§] identifies comparisons within a single study. ADAR constructs are excluded from observed-site comparisons because endogenous A-to-I editing complicates direct attribution of their raw editing profiles.

| Pair | Deaminase | Match | Gene OR | Site shared | Cov. null |
| --- | --- | --- | --- | --- | --- |
| ABEmax 565401 × ABEmax 660112 | TadA | Same construct | 9.84 | 54.0% | 458× |
| ABE8e 811343 × ABE8e 1086170 | TadA | Same construct | 7.34 | 19.1% | 143× |
| ABEmax 565401 × ABEmax-E59A/V106W | TadA | Same deaminase | 7.92 | 22.9% | 200× |
| ABE9 811343 × ABE9.1 811343[§] | TadA | Same deaminase | 11.00 | 21.8% | 141× |
| BE3 498063 × BE4max 660112 | rat APOBEC1 | Same deaminase | 11.10 | 21.3% | 171× |
| ABEmax 660112 × ABEmax-E59A/V106W | TadA | Same deaminase | 6.56 | 21.1% | 211× |
| ABE9 811343 × ABEmax-E59A/V106W | TadA | Same deaminase | 4.95 | 17.9% | 128× |
| ABEmax 660112 × ABE8e 811343 | TadA | Same deaminase | 7.93 | 17.6% | 195× |
| ABE8e 811343 × miniABEmax-V82G | TadA | Same deaminase | 2.51 | 17.6% | 137× |
| ABEmax 660112 × miniABEmax-V82G | TadA | Same deaminase | 1.88 | 17.4% | 148× |
| ABEmax 565401 × miniABEmax-V82G[§] | TadA | Same deaminase | 2.79 | 17.3% | 92× |
| ABEmax 660112 × ABE8e 1086170 | TadA | Same deaminase | 6.42 | 17.1% | 133× |
| ABE8e 1086170 × ABE9 811343 | TadA | Same deaminase | 4.88 | 16.1% | 75× |
| ABEmax 565401 × ABE9 811343 | TadA | Same deaminase | 5.20 | 15.8% | 115× |
| ABE8e 1086170 × miniABEmax-V82G | TadA | Same deaminase | 2.05 | 15.8% | 61× |
| ABEmax 565401 × ABE8e 1086170 | TadA | Same deaminase | 4.16 | 15.7% | 111× |
| ABEmax 660112 × ABE9 811343 | TadA | Same deaminase | 10.60 | 15.5% | 138× |
| ABE9 811343 × miniABEmax-V82G | TadA | Same deaminase | 2.78 | 15.3% | 70× |
| miniABEmax-V82G × ABEmax-E59A/V106W | TadA | Same deaminase | 2.72 | 15.3% | 105× |
| ABE9.1 811343 × ABEmax-E59A/V106W | TadA | Same deaminase | 5.30 | 15.0% | 102× |
| ABE8e 1086170 × ABEmax-E59A/V106W | TadA | Same deaminase | 3.55 | 14.8% | 106× |
| ABEmax 565401 × ABE8e 811343 | TadA | Same deaminase | 4.60 | 14.2% | 121× |

*continued on next page*

*Supplementary Table S11, continued.*

| Pair | Deaminase | Match | Gene OR | Site shared | Cov. null |
|---|---|---|---|---|---|
| ABE8e 1086170 × ABE9.1 811343 | TadA | Same deaminase | 4.16 | 13.7% | 73× |
| ABEmax 565401 × ABE9.1 811343 | TadA | Same deaminase | 4.32 | 13.5% | 117× |
| ABE9.1 811343 × miniABEmax-V82G | TadA | Same deaminase | 3.52 | 13.5% | 71× |
| ABEmax 660112 × ABE9.1 811343 | TadA | Same deaminase | 6.53 | 12.7% | 109× |
| ABE8e 811343 × ABE9 811343[§] | TadA | Same deaminase | 5.73 | 11.1% | 95× |
| ABE8e 811343 × ABEmax-E59A/V106W | TadA | Same deaminase | 2.57 | 8.7% | 77× |
| ABE8e 811343 × ABE9.1 811343[§] | TadA | Same deaminase | 3.48 | 7.1% | 59× |
| BE4max 660112 × BE4max-A3A 660112[§] | rat APOBEC1 × APOBEC3A | Cross deaminase | 2.59 | 18.9% | 118× |
| BE3 498063 × BE4max-A3A 660112 | rat APOBEC1 × APOBEC3A | Cross deaminase | 1.41 | 17.3% | 177× |

Table S12: **RNA-sequencing datasets and editor constructs included in the study.** The study comprises 14 editor datasets representing 12 distinct constructs across nine independent studies and three deaminase families, with 52 treated and 43 control RNA-sequencing libraries and 3.6 to 6.3 million covered coding target positions per dataset. ABEmax and ABE8e were each characterized independently in two studies. The table reports the study accession, deaminase, number of covered coding target positions and numbers of treated and matched control libraries for each construct. Control libraries were shared between constructs where applicable and counted once in the overall total.

| Editor construct | Accession | Deaminase (class) | Covered universe | Tr. / ctrl | Source |
|---|---|---|---|---|---|
| CBE (BE3) | PRJNA498063 | rat APOBEC1 (CBE) | 6.26M C | 13 / 13 | [6] |
| ABE (ABEmax) | PRJNA565401 | TadA (ABE) | 5.06M A | 6 / 9 | [47] |
| ADAR2DD-E488Q | PRJNA1112529 | human ADAR2 (ADAR) | 5.31M A | 3 / 4 | [48] |
| MCP-ADAR1dd | PRJNA1393754 | human **ADAR1** (ADAR) | 5.67M A | 1 / 1 | [49] |
| REPAIRv1 | PRJNA414340 | human ADAR2 (ADAR) | 5.65M A | 1 / 1 | [5] |
| ABE (ABE8e) | PRJNA811343 | TadA (ABE) | 3.74M A | 3 / 1 | [50] |
| ABE (ABE9) | PRJNA811343 | TadA (ABE) | 3.76M A | 3 / 1 | [50] |
| ABE (ABE9.1) | PRJNA811343 | TadA (ABE) | 3.56M A | 3 / 1 | [50] |
| ABEmax | PRJNA660112 | TadA (ABE) | 4.47M A | 3 / 6 | [51] |
| ABE8e | PRJNA1086170 | TadA (ABE) | 4.69M A | 3 / 3 | [52] |
| BE4max | PRJNA660112 | rat APOBEC1 (CBE) | 4.15M C | 3 / 6 | [51] |
| BE4max-A3A(Y130F) | PRJNA660112 | human APOBEC3A (CBE) | 4.89M C | 3 / 6 | [51] |
| *Engineered low-off-target variants, both redesigns of ABEmax* | | | | | |
| miniABEmax-V82G | PRJNA565401 | TadA (ABE) | 4.98M A | 6 / 9 | [47] |
| ABEmax-E59A/V106W | PRJNA660634 | TadA (ABE) | 3.78M A | **1** / 5 | [19] |

Table S13: **Predictive performance for cytidine RNA edits capable of introducing premature stop codons.** BE-RNAmap and four alternative models were evaluated on 458,288 covered coding cytidines in the BE3 dataset whose C-to-U conversion would create a premature stop codon, using held-out-gene predictions. The table reports editing-index enrichment within the top 0.1% of ranked positions; “Burden @1%”, the percentage of all edited reads in the universe that fall within the top 1% of ranked positions, which measures how much of the total editing burden a small panel captures; “$\text{Sp.}^{+}$”, the Spearman rank correlation between predicted and measured editing rate computed over edited positions only; and discrimination measured by AUROC and area under the precision–recall curve (AUPRC). Asterisks indicate improvements over the strongest alternative model at nominal $P < 0.05$, assessed using a one-sided paired gene-block bootstrap.

| Modality | Enr. @0.1% | Burden @1% | $\text{Sp.}^{+}$ | AUROC | AUPRC |
| --- | --- | --- | --- | --- | --- |
| Structure only | 2.48× | 2.2% | 0.162 | 0.641 | 0.468 |
| $k$-mer | 4.02× | 3.5% | 0.322 | 0.812 | 0.693 |
| PWM | 5.03× | 4.7% | 0.541 | 0.923 | 0.857 |
| RNA-FM only | 6.91× | 7.4% | 0.682 | 0.941 | 0.890 |
| BE-RNAmap | **7.34**× | **7.9%*** | **0.706*** | **0.945*** | **0.898*** |

Table S14: **Specificity of editing-index enrichment to the expected nucleotide substitution.** Editing-index enrichment was compared across the three possible nucleotide substitutions at the same reference base within the predicted top-0.1% BE-RNAmap panels. For TadA and ADAR editors, the expected conversion is A→G and the alternative channels are A→C and A→T; for APOBEC editors, the corresponding conversions are C→T, C→A and C→G. Each channel was normalized to its own transcriptome-wide editing index. For ADAR editors, enrichment was calculated using the positive treated-minus-control editing-rate difference. Alternative-channel values exclude SNP-like positions, defined as positions with a mismatch fraction $\geq 90\%$ in any channel. The final column reports expected-channel enrichment divided by the stronger of the two alternative-channel enrichments.

| Editor | On-channel | Alternative 1 | Alternative 2 | On/off enrichment ratio |
| --- | --- | --- | --- | --- |
| **TadA** *expected A→G; alternatives A→C, A→T* | | | | |
| ABEmax (565401) | 31.91× | 0.88× | 1.18× | 27.1× |
| ABEmax (660112) | 19.26× | 0.93× | 1.25× | 15.5× |
| miniABEmax-V82G (565401) | 14.43× | 0.55× | 0.93× | 15.5× |
| ABE8e (811343) | 12.66× | 1.22× | 1.51× | 8.4× |
| ABE9.1 (811343) | 11.82× | 0.88× | 1.25× | 9.5× |
| ABE9 (811343) | 11.14× | 0.92× | 0.79× | 12.1× |
| ABE8e (1086170) | 10.60× | 0.50× | 0.54× | 19.8× |
| ABEmax-E59A/V106W (660634) | 8.94× | 0.48× | 0.73× | 12.2× |
| **APOBEC** *expected C→T; alternatives C→A, C→G* | | | | |
| BE4max-A3A (660112) | 82.77× | 0.55× | 0.76× | 109.6× |
| BE4max (660112) | 9.11× | 0.64× | 0.20× | 14.2× |
| BE3 (498063) | 8.64× | 1.04× | 0.64× | 8.3× |
| **ADAR** *expected A→G; alternatives A→C, A→T* | | | | |
| ADAR2DD-E488Q (1112529) | 11.95× | 2.47× | 1.06× | 4.8× |
| REPAIRv1 (414340) | 11.45× | 1.31× | 1.55× | 7.4× |
| MCP-ADAR1dd (1393754) | 9.06× | 1.54× | 1.18× | 5.9× |

Table S15: **Comparison with published RNA off-target prediction models.** Both released RNAOffScan models (STL and SNL) were evaluated without retraining across three cytidine editor datasets and compared with transferred BE-RNAmap out-of-fold predictions. Coverage-only rankings and target-trained BE-RNAmap predictions (trained on the same construct and evaluated on held-out genes) serve as references. All predictors within each comparison were evaluated on the same set of eligible positions shared by the source and target constructs, as in Supplementary Table S10. Performance is reported using per-site AUROC and editing-index enrichment. Confidence intervals were estimated using 1,000 paired gene-level bootstrap replicates. Bold indicates the highest point estimate for each metric, excluding the target-trained reference.

| Prediction model | Training-data relationship | AUROC [95% CI] | Editing-index enrichment, fold [95% CI] | |
| --- | --- | --- | --- | --- |
| | | | Top 0.1% | Top 1% |
| **BE4max (660112)** *rat APOBEC1-based editor* | | | | |
| Coverage only | No training | 0.615 [0.611, 0.620] | 1.42 [1.23, 1.63] | 1.31 [1.25, 1.38] |
| RNAOffScan STL | Independent study | 0.724 [0.722, 0.725] | 3.52 [3.03, 4.33] | 3.64 [3.45, 3.85] |
| RNAOffScan SNL | Independent study | 0.765 [0.763, 0.766] | 5.28 [4.85, 5.74] | 5.06 [4.87, 5.27] |
| BE-RNAmap, transferred from BE3 498063 | Independent study | **0.818** [0.816, 0.820] | **8.84** [8.16, 9.47] | **7.16** [6.80, 7.57] |
| BE-RNAmap, target-trained | Target-trained, held-out genes | 0.821 [0.820, 0.823] | 9.14 [8.39, 9.99] | 7.14 [6.72, 7.70] |
| **BE3 (498063)** *rat APOBEC1-based editor* | | | | |
| Coverage only | No training | 0.602 [0.597, 0.606] | 0.65 [0.55, 0.79] | 0.82 [0.75, 0.89] |
| RNAOffScan STL | Training study, samples not overlapping | 0.803 [0.802, 0.803] | 3.88 [3.72, 4.10] | 3.71 [3.63, 3.80] |
| RNAOffScan SNL | Training study, samples not overlapping | 0.863 [0.863, 0.864] | 5.11 [4.93, 5.31] | 4.68 [4.61, 4.75] |
| BE-RNAmap, transferred from BE4max 660112 | Independent study | **0.930** [0.930, 0.931] | **7.98** [7.74, 8.23] | **6.52** [6.38, 6.66] |
| BE-RNAmap, target-trained | Target-trained, held-out genes | 0.946 [0.946, 0.947] | 8.75 [8.48, 8.99] | 7.13 [6.99, 7.27] |
| **BE4max-A3A (660112)** *human APOBEC3A-based editor* | | | | |
| Coverage only | No training | 0.532 [0.527, 0.536] | **2.52** [1.89, 3.05] | **1.85** [1.68, 2.02] |
| RNAOffScan STL | Independent study | 0.575 [0.573, 0.577] | 0.47 [0.38, 0.57] | 0.59 [0.51, 0.68] |
| RNAOffScan SNL | Independent study | 0.600 [0.598, 0.602] | 0.33 [0.27, 0.39] | 0.46 [0.39, 0.54] |
| BE-RNAmap, transferred from BE3 498063 | Independent study | **0.639** [0.637, 0.642] | 0.56 [0.31, 1.04] | 0.53 [0.43, 0.67] |
| BE-RNAmap, target-trained | Target-trained, held-out genes | 0.773 [0.771, 0.776] | 83.20 [67.28, 99.28] | 22.93 [20.73, 25.19] |
